# Complementary Affinity Proteomics Reveals Broad Repertoire of Platelet Proteins Modified by ABO(H) Blood Group Antigens

**DOI:** 10.64898/2026.12.08.772367

**Authors:** Prisca Hamm, Kelsey Rodrigues, Brett Cardenas, Angad Gothra, Katherine H. Tiemeyer, Sean R. Stowell, Ea Kristine Clarisse Tulin, Richard D. Cummings, Marie A. Hollenhorst, Key Points

## Abstract

ABO blood group is a risk factor for thrombosis and bleeding, which are important causes of morbidity and mortality. On a population level, ABO genotype is the most important inherited risk factor for thrombosis. Despite this, the underlying mechanisms by which ABO blood group impacts hemostasis and thrombosis remain incompletely understood. Platelets are critical mediators of blood clotting and are known to be modified by the glycan epitopes that define ABO blood group (A, B, and H), but the repertoire of platelet proteins that carry these glycans has not been fully characterized and methods that allow the selective enrichment of proteins that carry ABO(H) antigens previously did not exist.

To surmount this challenge and to determine which platelet glycoproteins are modified with ABO(H) antigen glycans, we developed a two-pronged affinity proteomics strategy to systematically identify H-antigen-carrying glycoproteins from blood type O platelets. Using antibodies with verified specificity, we isolated H-antigen-carrying proteins either directly or after enzymatic conversion of H- to B-antigens. We found that there are many platelet glycoproteins that can be modified by ABO(H) antigen glycans. Mass spectrometry-based proteomics revealed an overlapping set of 238 proteins. Furthermore, we discovered and verified the presence of ABO(H) antigens on several proteins with important roles in platelet function, including P-Selectin, Density-enhanced Phosphatase-1 (DEP1), Integrin alpha-5 (ITGA5) and Integrin alpha-6 (ITGA6). We provide the first inventory of platelet glycoproteins bearing ABO(H) antigens, as well as methods for the isolation and identification of ABO(H) modified glycoproteins, laying a foundation for a comprehensive mechanistic understanding of the association between ABO blood group and risk of thrombosis and hemorrhage and other pathological conditions.

**Data Sharing Statement:** The mass spectrometry proteomics data have been deposited to the ProteomeXchange Consortium via the PRIDE^1^ partner repository with the dataset identifier PXD087418 (access token: Abh0toScgZ0j). Uncropped Western blot data have been deposited to Harvard Dataverse (https://dataverse.harvard.edu/previewurl.xhtml?token=aadf7db4-bc12-4528-b4be-36c33c4d155c).

**Key Points:**

- Two complementary enrichment strategies identified 238 candidate ABO(H) blood group antigen carrying platelet proteins via proteomics.
- Proteins with important roles in thrombosis and hemostasis were shown to carry ABO(H) antigens, including P-selectin.

## Introduction

Thrombosis (clotting) and hemorrhage (bleeding) are among the leading causes of death worldwide.^2,3^ ABO blood group is reproducibly associated with risk for both outcomes. Blood type O individuals are at higher risk for bleeding than those with non-O blood types (A, B or AB), while non-O individuals conversely have an increased risk of thrombotic events.^4–9^ On a population level, ABO genotype is the most important inherited risk factor for thrombosis.^10^ Although the association between ABO blood group status and risk for thrombosis or hemorrhage has been observed across many epidemiologic studies, the underlying biochemical mechanisms remain incompletely understood.

The ABO blood group system is characterized by the A, B, and H glycan epitopes (**Figure 1A**). Glycans (carbohydrate chains consisting of covalently linked monosaccharides) attached to proteins (glycoproteins) via threonine or serine (O-glycans) or asparagine (N-glycans), can have major impacts on the protein’s structure, stability and function.^11^ The ABO(H) antigens can be found at the end of glycan chains for example on red blood cells, platelets and endothelial cells.^12^

**Figure 1.**
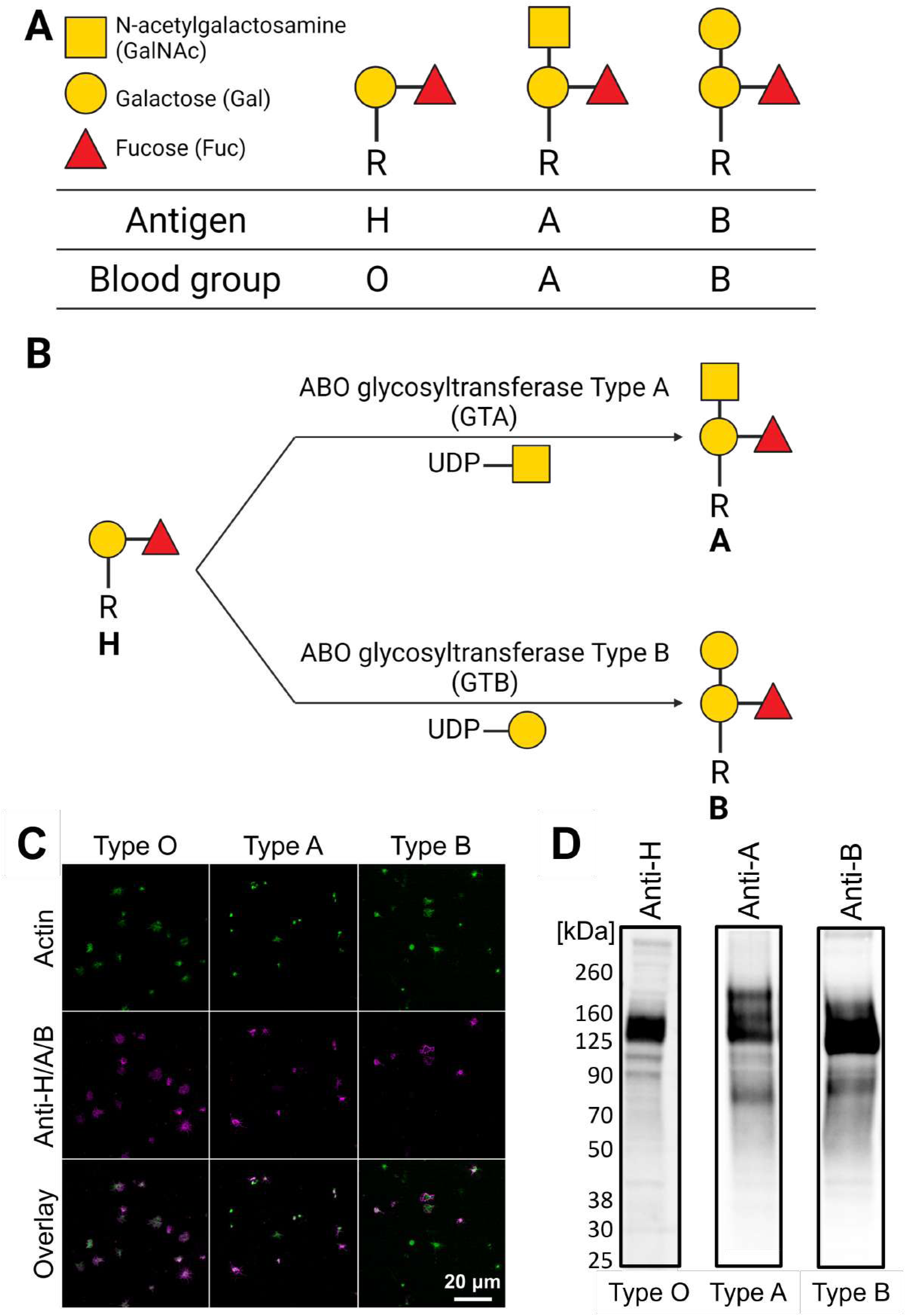
Platelets carry ABO(H) antigens. (A) The ABO blood groups are defined by the glycan antigens A, B and H. (B) The H-antigen, consisting of a fucose α1,2-linked to a galactose, is the precursor for the A- or B-antigen, which are synthesized by human ABO glycosyltransferase type A or B and carry an additional α1,3-linked *N*-acetylgalactosamine or galactose, respectively. R: underlying glycan. Monosaccharides are depicted according to the Symbol Nomenclature for Glycans standards.^58^ (C) Confocal microscopy images showing fluorescent staining of actin and ABO(H) antigens on platelets from O, A and B donors, respectively. (D) Anti-H-antigen, Anti-A-antigen and Anti-B-antigen Western blots of platelet lysates from type O, A and B donors, respectively. The blots indicate that there are numerous ABO(H) antigen carrying platelet glycoproteins.

The ABO blood types arise from polymorphisms of the gene encoding the ABO glycosyltransferase enzyme. Individuals with blood type O express the H-antigen, which is also present in type A, B and AB individuals, where it serves as a precursor for the A- and/or B-antigen (**Figure 1B**). The H-antigen consists of a galactose linked to a fucose. Type A individuals express ABO glycosyltransferase type A (GTA) which can synthesize the A-antigen by attachment of *N*-acetylgalactosamine from uridine diphosphate (UDP) *N*-acetylgalactosamine to the H-antigen. Type B individuals express ABO glycosyltransferase type B (GTB) that converts the H-antigen to the B-antigen by adding galactose from UDP-galactose. Individuals with blood type AB have both types of the enzyme, while type O individuals have an inactive form.^13^

Platelets play a central role in hemostasis. Upon exposure to damaged endothelium, they adhere to subendothelial matrix proteins, become activated, and release granule contents that promote platelet aggregation and activation of the coagulation cascade. Von Willebrand Factor (VWF) mediates the initial interaction between platelets and damaged blood vessel walls by binding to collagen and platelet glycoprotein (GP) Ib. VWF also serves as a carrier protein for blood coagulation factor VIII (FVIII), which is essential for the activation of clotting factors.^14^ Dysregulation of these processes contributes to pathological thrombosis and hemorrhage.

Plasma levels of coagulation factors vary by blood type, and these differences have been considered as the main explanation for the association between ABO blood type and risk of bleeding and thrombosis. Type O individuals have lower plasma concentrations of VWF and FVIII compared with individuals who have non-O blood types.^15–18^ Furthermore, it has been shown that type O VWF is more susceptible to proteolysis by ADAMTS13 than non-O VWF.^19^

Several recent studies, however, have suggested that the lower levels of VWF and FVIII in blood type O vs non-O individuals may not entirely explain the association of blood type O with higher risk of bleeding and lower risk of clotting. A genome-wide association study identified the ABO locus as main factor influencing primary hemostasis as measured using a Platelet Function Analyzer (PFA-100) and revealed that the variations in VWF and FVIII levels alone do not fully account for the influence of ABO blood type on PFA-100 closure times.^20^ Similarly, Mehic et al. explored the observation that blood group O is associated with higher bleeding severity in patients with bleeding of unknown cause and found that this causality remains after adjustment for VWF and FVIII levels.^4^ Another study demonstrated that in a microfluidic flow chamber assay, platelets from type O blood demonstrated impaired binding to VWF compared to non-O platelets.^21^ Analytical modeling suggested that these differences were likely caused by alterations in the binding kinetics between GPIb and VWF.^21^ In prior work, we used mass spectrometry to verify the presence of the ABO(H) antigens on the ectodomain of GPIbα.^22^

Previous investigations have indicated the presence of ABO(H) antigens on several other platelet glycoproteins, including GPIIa, GPIIb, GPIIIa, GPIV, GPV and platelet endothelial cell adhesion molecule 1 (PECAM1).^23–25^ The antigens were also found on plasma proteins like VWF, FVIII and alpha-2-macroglobulin (A2M).^26–28^ Much of the previously published data, however, relies on immunoassays performed with reagents with uncharacterized specificities.^29^ Furthermore, to our knowledge, an approach for the unbiased, comprehensive identification of ABO(H) carrying glycoproteins has not been previously developed. Despite the fact that the presence of ABO(H) antigens on platelets has been known for more than 7 decades and the clinical importance of ABO type as risk factor for thrombosis and hemorrhage, the mechanism by which ABO(H) blood group antigens impact hemostasis and the full repertoire of proteins carrying the antigens remain unknown.^30^ Bridging these knowledge gaps is crucial to help identify those patients at the highest risk for hemorrhage or thrombosis. Additionally, a better understanding of how ABO(H) antigens affect hemostasis could lead to the development of new and improved therapeutic strategies to treat and prevent bleeding or thrombotic events.

There is no comprehensive list of glycoproteins that carry ABO(H) antigens for any tissue or cell type, because methods for the selective enrichment of glycoproteins carrying a specific glycan epitope are limited. Lectins are the most widely used tools, such as *Ulex europaeus* agglutinin I (UEA-I), for detection of H-antigen, and *Helix pomatia* agglutinin (HPA), for the detection of A-antigen, however, they also bind many other glycans.^31^ The lack of a specific, well-characterized anti-H reagent has been a longstanding limitation in the field. The development of a novel lamprey-derived anti-H reagent by Tulin et al. with high specificity enabled us to reliably detect H-antigen modified glycoproteins.^32^ We developed two new immunoprecipitation strategies to isolate glycoproteins that carry the H-antigen from platelets of three type O donors, using specific antibodies previously characterized by glycan array.^31,32^ Enriched proteins were identified via mass spectrometry. Common candidate proteins from both approaches were analyzed bioinformatically. Western blots were performed to confirm the presence of ABO(H) antigens on selected proteins.

## Methods

### Materials

Expired apheresis platelets of blood type A, B, or O were obtained from Bloodworks Northwest and the Brigham and Women’s Hospital blood bank. A list of materials and vendors is available in the Supplemental Information (SI).

### Lysis of human apheresis platelets

Platelets were pelleted by centrifugation and washed with cold (4 °C) PBS and then lysed in radio-immunoprecipitation-assay (RIPA) buffer for 30 min on ice. Total protein concentration was measured using a bicinchoninic acid (BCA) assay. Further details are available in the SI.

### Western blot analyses

Proteins were separated by sodium dodecyl sulfate-polyacrylamide gel electrophoresis and transferred to a nitrocellulose membrane. Membranes were blocked in Intercept blocking buffer for 1 h at room temperature (RT). Anti-A and anti-B^33^ were diluted 1:10 in blocking buffer containing 0.2% Tween 20; anti-H^32^ was used in a final concentration of 10 ug/mL in Intercept (PBS) blocking buffer containing 0.1% Tween 20. Antibodies were incubated either at RT for 1 h or overnight at 4 °C. Further details are available in the SI.

### Enrichment of H-antigen carrying glycoproteins from type O platelet lysates

Reduced and alkylated type O platelet lysate was treated with fucosidases (FE) for hydrolysis of fucose from glycans. A control sample without FE treatment was prepared. Platelet lysates were pre-cleared with sheep anti-rat IgG Dynabeads.

Immunoprecipitation was completed by incubating samples containing 400 μg total protein with 10 μg of anti-H antibody overnight at 4 °C and enrichment of immunocomplexes was performed with 100 μL sheep anti-rat IgG Dynabeads overnight at 4 °C. Beads were washed and frozen until mass spectrometry (MS) analysis. These experiments were performed in triplicate for three different donors. Further details are available in the SI.

### Enrichment of B-antigen carrying glycoproteins from GTB-treated type O platelet lysates

Reduced and alkylated type O platelet lysate was treated with or without GTB to convert H- to B-antigens. Platelet lysates were pre-cleared with anti-mouse IgM Dynabeads.

Immunoprecipitation was completed by incubating samples containing 400 μg total protein with 1.92 μg of anti-B antibody overnight at 4 °C and enrichment of immunocomplexes was performed with 100 μL rat anti-mouse IgM Dynabeads overnight at 4 °C. Beads were washed and frozen until MS analysis. These experiments were performed in triplicate for the three donors used in the anti-H enrichment approach described above. Further details are available in the SI.

### On bead digestion, tandem mass tag (TMT) labeling and mass spectrometry

After on-bead tryptic digestion, peptides were labelled with TMTpro reagents (ThermoFisher Scientific). The samples were acidified and desalted, dried in a SpeedVac and reconstituted with 5% acetonitrile, 5% formic acid for LC-MS/MS analysis on an Orbitrap Eclipse mass spectrometer coupled to a Proxeon NanoLC-1000 UHPLC (Thermo Fisher Scientific). Further details are available in the SI.

### Mass spectrometry data analysis

Database searching included all entries from the human UniProt Database^34^ concatenated with all protein sequences in reversed order.^35^ Raw files were converted to mzXML, and monoisotopic peaks were re-assigned using Monocle.^36^ Searches were performed with Comet.^37^ TMTpro labels on lysines and peptide N-termini (+304.207 Da), and carbamidomethylation of cysteines (+57.021 Da) were set as static modifications; oxidation of methionines (+15.995 Da) was set as variable modification. TMT reporter ion intensities were measured using a 0.003 Da window around the theoretical m/z for each reporter ion. Proteins were quantified by summing reporter ion counts across all peptide-spectrum matches.

Proteins detected across all three donors were identified and averaged. The volcano plots show log2-transformed protein ratios of sample versus control on the x-axis and log10 LFQ protein intensities on the y-axis.

Enrichment analysis was performed for the 238 proteins of interest in R (version 4.5.2). Further details are available in the SI.

### Treatment of type A platelet lysates with α-N-acetylgalactosaminidase (Azyme)

Type A platelet lysate was treated with an exo-α-*N*-acetylgalactosaminidase (GalNAcEXO, Azyme) for removal of terminal *N*-acetylgalactosamine (GalNAc) on glycans. A control sample without Azyme was prepared. Further details are available in the SI.

### Treatment of type B platelet lysates with α-galactosidase (Bzyme)

Type B platelet lysate was treated with an α-galactosidase (Bzyme) for removal of terminal galactose (Gal) on glycans. A control sample without Bzyme was prepared. Further details are available in the SI.

## Results

### Western blot analysis of human platelet lysates suggests the presence of numerous ABO(H)-antigen carrying proteins

Staining platelets from donors with blood type O, A and B with anti-H, anti-A and anti-B antibodies respectively and confocal microscopy imaging confirmed the presence of ABO(H) antigens on their surfaces (**Figure 1C**). We have previously validated the binding specificities of these antibodies by glycan microarray.^31,32^ We then lysed type O, A and B platelets and performed Western blot analysis with the anti-H, anti-A and anti-B antibodies. Each blot showed multiple immunoreactive bands with apparent molecular masses ranging from approximately 50 to 250 kDa, suggesting that human platelets contain many proteins carrying ABO(H) blood group antigens (**Figure 1D**).

### Immunoprecipitation of H-antigen carrying proteins from type O platelets with anti-H

H-antigen carrying glycoproteins were immunoprecipitated from platelet lysates of three type O donors using the anti-H reagent developed by Tulin et al.^32^ To prepare a control sample, a mixture of fucosidase enzymes (FE) was added to the lysates to cleave fucose from the H-antigen, which results in impeded reactivity with anti-H. The effectiveness of this treatment has been demonstrated before and was confirmed here by Western blot **Figure S1**.^32^ The immunocomplexes were isolated using anti-rat IgG beads (**Figure 2A**). After on-bead tryptic digestion, peptides were 18-plex TMT labeled. Samples were prepared in triplicate and measured by mass-spectrometry.

**Figure 2.**
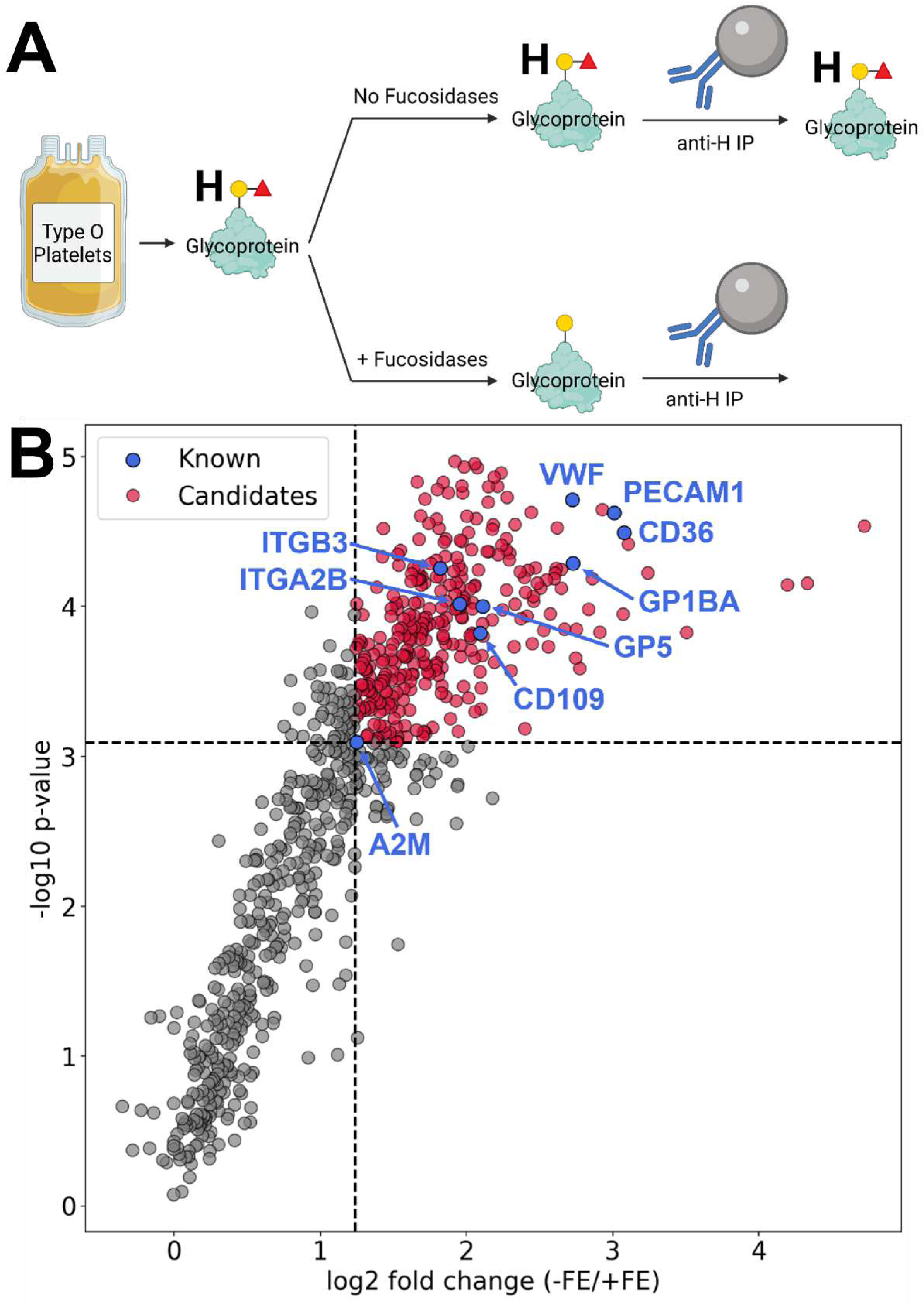
Anti-H immunoprecipitation reveals 323 candidate H-antigen modified platelet glycoproteins. (A) Schematic illustration of the immunoprecipitation (IP) procedure. H-antigen carrying proteins from type O platelets are isolated using anti-H. In the control sample, fucosidases (FE) are added, which remove the fucose from the H-antigen and thereby impair the reactivity with the anti-H-antibody. (B) Volcano plot of the 1300 identified proteins. Proteins shown to carry ABO(H) antigen in previous studies (blue) were used to select cutoff values. The 323 proteins that lie above the cutoffs are considered as ABO(H) antigen carrying platelet protein candidates (red). x-axis: log2 fold change (-FE/+FE), y-axis: -log10 p-value.

A total of 1300 proteins were identified (**Figure 2B**), of which 797 were detected in all 3 donors. 783 of these were found in higher abundance in the experimental samples without FE, while 14 were more abundant in the control samples treated with FE. The 20 proteins with the highest fold change values are listed in **Table 1**.^,i^ The complete table is provided in the SI (**Table S2**). Proteins known from literature to carry ABO(H)-antigens (gene symbols: CD36^25^, CD109^38^, GP1BA^22^, GP5^25^, PECAM1^24^, VWF^26^, A2M^28^, ITGA2B^24^, ITGB3^24^) were used to select cutoff values for -log10(p-value) (3.09) and log2(fold change) (1.24), yielding 323 candidate proteins.

**Table 1.** The 20 proteins with the highest fold change values from the anti-H enrichment. Proteins previously shown to carry ABO(H) antigens are highlighted.

| **Gene Symbol** | **Protein Name** | **-log10(p-value)** | **log2(fold change)** |
|---|---|---|---|
| ICAM2 | Intercellular adhesion molecule 2 | 4.535 | 4.723 |
| CD58 | Lymphocyte function-associated antigen 3 | 4.154 | 4.333 |
| SELP | P-Selectin | 4.143 | 4.196 |
| BSG | Basigin | 3.825 | 3.507 |
| ANO6 | Anoctamin 6 | 4.223 | 3.242 |
| SUSD1 | Sushi domain-containing protein 1 | 4.415 | 3.108 |
| CD36 | Platelet glycoprotein 4 | 4.493 | 3.077 |
| DAG1 | Dystroglycan 1 | 3.948 | 3.073 |
| PECAM1 | Platelet endothelial cell adhesion molecule | 4.627 | 3.010 |
| ITGA6 | Integrin alpha-6 | 4.645 | 2.930 |
| TMEM63A | Mechanosensitive cation channel TMEM63A | 3.827 | 2.914 |
| ITGA5 | Integrin alpha-5 | 4.185 | 2.863 |
| ECE1 | Endothelin converting enzyme 1 | 3.980 | 2.837 |
| ITGAV | Integrin alpha-V | 3.586 | 2.777 |
| STAB1 | Stabilin-1 | 3.846 | 2.754 |
| LNPEP | Leucyl-cystinyl aminopeptidase | 3.655 | 2.748 |
| GP1BA | Platelet glycoprotein Ib alpha chain | 4.289 | 2.727 |
| VWF | Von Willebrand factor | 4.713 | 2.722 |
| CD84 | SLAM family member 5 | 3.847 | 2.672 |
| TRPC6 | Short transient receptor potential channel 6 | 4.120 | 2.650 |

### Immunoprecipitation of H-antigen carrying proteins from type O platelets with anti-B after conversion to B-antigen

To isolate H-antigen bearing glycoproteins from type O platelet lysates using a different approach, we enzymatically converted the H-antigens to B-antigens by adding ABO glycosyltransferase type B (GTB) and UDP-galactose. The successful conversion was confirmed by Western blot (**Figure S2)**. As a control, a sample without GTB was prepared, where conversion to B-antigens did not take place. The proteins originally carrying H-antigens, now converted to B-antigens, were immunoprecipitated by adding murine IgM anti-B antibody. The immunocomplexes were captured with anti-mouse IgM beads (**Figure 3A**). The experimental and control samples were prepared in triplicate for the same three donors that were previously used for the anti-H approach. On-bead tryptic digestion was performed, peptides were TMT-labeled and measured by mass spectrometry.

**Figure 3.**
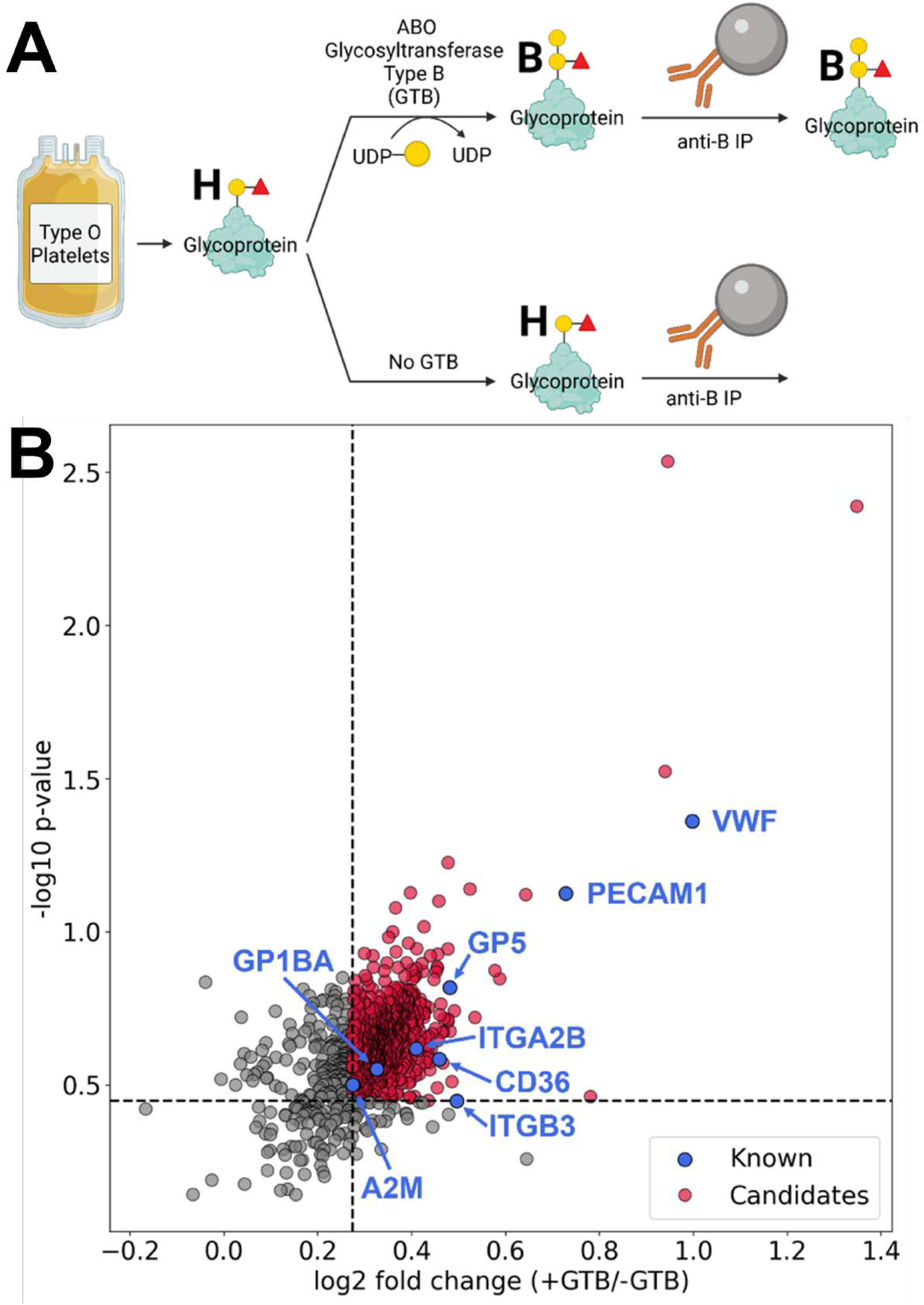
Anti-B immunoprecipitation reveals 661 candidate H-antigen modified platelet glycoproteins. (A) Schematic illustration of the immunoprecipitation (IP) procedure. H-antigens on proteins from type O platelets are converted to B-antigens by incubation with UDP-galactose and ABO glycosyltransferase type B (GTB). The proteins are isolated by anti-B IP. In the control sample, no GTB is added. (B) Volcano plot of the 1516 identified proteins (GTB was excluded). Proteins shown to carry ABO(H) antigen in previous studies (blue) were used to select cutoff values. The 661 proteins that lie above the cutoffs are considered as ABO(H) antigen carrying platelet protein candidates (red). x-axis: log2 fold change (+GTB/-GTB), y-axis: -log10 p-value.

A total of 1517 proteins were identified (**Figure 3B**). 985 proteins were detected across all 3 donors. Of these, 980 proteins were more enriched in the +GTB condition, while 5 were more enriched in the -GTB control.

The 20 proteins with the highest fold change values are listed in **Table 2**. The full dataset is provided in the SI (**Table S3**). Again, cutoffs for -log10(p-value) (0.448) and log2(fold change) (0.273) were defined using previously reported ABO(H)-modified proteins (gene symbols: CD36^25^, GP1BA^22^, GP5^25^, PECAM1^24^, VWF^26^, A2M^28^, ITGA2B^24^, ITGB3^24^). Applying these cutoffs resulted in a list of 661 candidate proteins.

**Table 2.** The 20 proteins with the highest fold change values from the anti-B enrichment. Proteins previously shown to carry ABO(H) antigens are highlighted.

| **Gene Symbol** | **Protein Name** | **-log10(p-value)** | **log2(fold change)** |
|---|---|---|---|
| MMRN1 | Multimerin-1 | 2.389 | 1.348 |
| VWF | Von Willebrand factor | 1.361 | 0.998 |
| ITGB1 | Integrin beta-1 | 2.536 | 0.946 |
| EMILIN1 | Emilin-1 | 1.524 | 0.940 |
| DYNC1H1 | Cytoplasmic dynein 1 heavy chain 1 | 0.462 | 0.781 |
| PECAM1 | Platelet endothelial cell adhesion molecule | 1.125 | 0.728 |
| SELP | P-Selectin | 1.121 | 0.643 |
| ACTN1 | Alpha-actinin-1 | 0.847 | 0.587 |
| BIN2 | Bridging integrator 2 | 0.874 | 0.577 |
| GSTO1 | Glutathione S-transferase omega-1 | 0.720 | 0.535 |
| CD84 | SLAM family member 5 | 1.140 | 0.524 |
| ITGB3 | Integrin beta-3 | 0.448 | 0.496 |
| GRHPR | Glyoxylate reductase/hydroxypyruvate reductase | 0.742 | 0.491 |
| TF | Transferrin | 0.511 | 0.486 |
| PDIA3 | Protein disulfide-isomerase A3 | 0.676 | 0.482 |
| GP5 | Platelet glycoprotein V | 0.819 | 0.481 |
| IDH2 | Isocitrate dehydrogenase [NADP], mitochondrial | 0.708 | 0.478 |
| ENO2 | Enolase 2 | 1.226 | 0.478 |
| INPPL1 | Phosphatidylinositol 3,4,5-trisphosphate 5-phosphatase 2 | 0.944 | 0.477 |
| PDIA4 | Protein Disulfide Isomerase Family A Member 4 | 0.714 | 0.477 |

### Bioinformatic analysis of candidate proteins

A total of 238 candidate proteins were identified by both enrichment approaches (**Figure 4A, Table S4**). We analyzed these proteins bioinformatically to determine the functions and pathways they are relevant for. We used the whole platelet proteome, containing 5025 proteins, as background dataset.^39^

**Figure 4.**
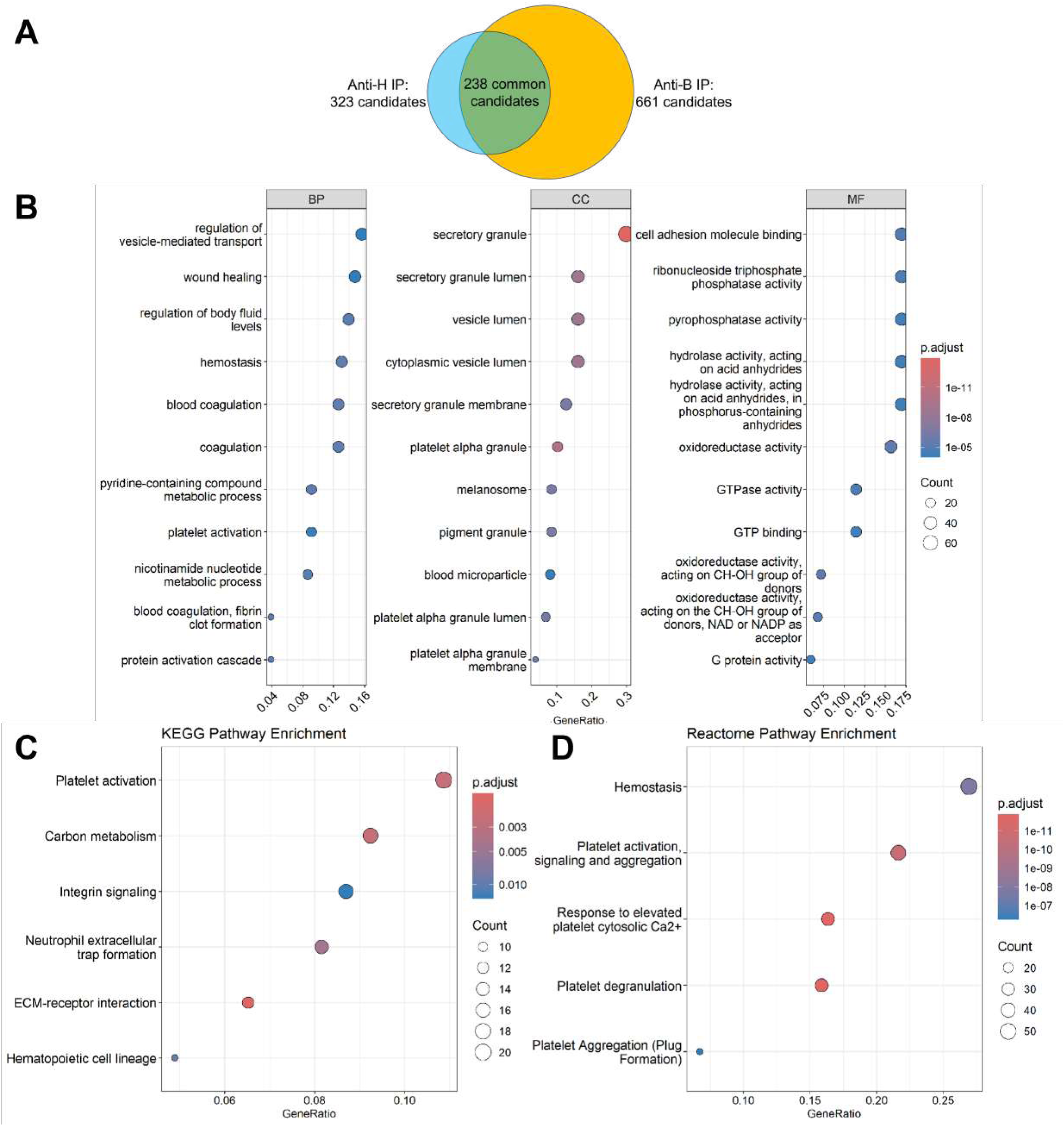
The 238 identified ABO(H) antigen carrying common candidate proteins are mainly involved in platelet function and hemostasis. (A) Venn diagram showing the overlap between candidates identified by anti-H and anti-B IP (immunoprecipitation). (B) Gene Ontology (GO) enrichment analysis. BP: biological processes, CC: cellular components, MF: molecular functions. (C) Kyoto Encyclopedia of Genes and Genomes (KEGG) pathway enrichment analysis. (D) Reactome pathway enrichment analysis.

Gene Ontology (GO) annotation divides terms into biological processes (BP), cellular components (CC) and molecular functions (MF) (**Figure 4B**).^40^ Enrichment analysis revealed that the identified candidate proteins are involved in several biological processes related to hemostasis and coagulation. 71 of the candidate proteins are found in secretory granules, 24 of them in platelet alpha-granules. The analysis also indicated that many proteins are involved in cell adhesion. Kyoto Encyclopedia of Genes and Genomes (KEGG) pathway enrichment analysis revealed platelet activation as most significantly enriched pathway (**Figure 4C**), while hemostasis, platelet activation, degranulation and aggregation were among the most enriched Reactome pathways (**Figure 4D**). ^41,42^

### Confirmatory Western blot analysis of previously characterized ABO(H) antigen modified platelet glycoproteins

To validate proteins identified in the proteomics analysis, we established a workflow to confirm the presence of ABO(H) antigens on individual candidate proteins. To this end, the protein of interest was immunoprecipitated from platelet lysate of type A, B and O donors and respective anti-A, anti-B and anti-H Western blotting was performed. To demonstrate that this workflow is effective and to confirm previous literature, we first applied it to platelet endothelial cell adhesion molecule (PECAM1, CD31), which among the proteins previously reported to carry ABO(H) antigens showed the highest fold change in the candidate lists of both the anti-H (#9) and the anti-B (#6) enrichment approach (**Table 1**, **Table 2**).^43^

For A-antigen detection, PECAM1 was immunoprecipitated from three samples: 1) type O platelet lysate, 2) type A platelet lysate, and 3) type A platelet lysate previously incubated with a recombinant α-*N*-acetylgalacosaminidase (Azyme), an enzyme that cleaves the *N*-acetylgalactosamine from the A-antigen. The samples were subjected to anti-A and anti-PECAM1 Western blotting. PECAM1 from type A platelet lysate showed reactivity with the anti-A antibody as indicated by the band at the expected molecular weight in both the anti-A and anti-PECAM1 blot, but not from type O platelet lysate or from type A platelet lysate treated with Azyme, where there was a band visible in the anti-PECAM1 blot, but not in the anti-A blot (**Figure 5A**).

**Figure 5.**
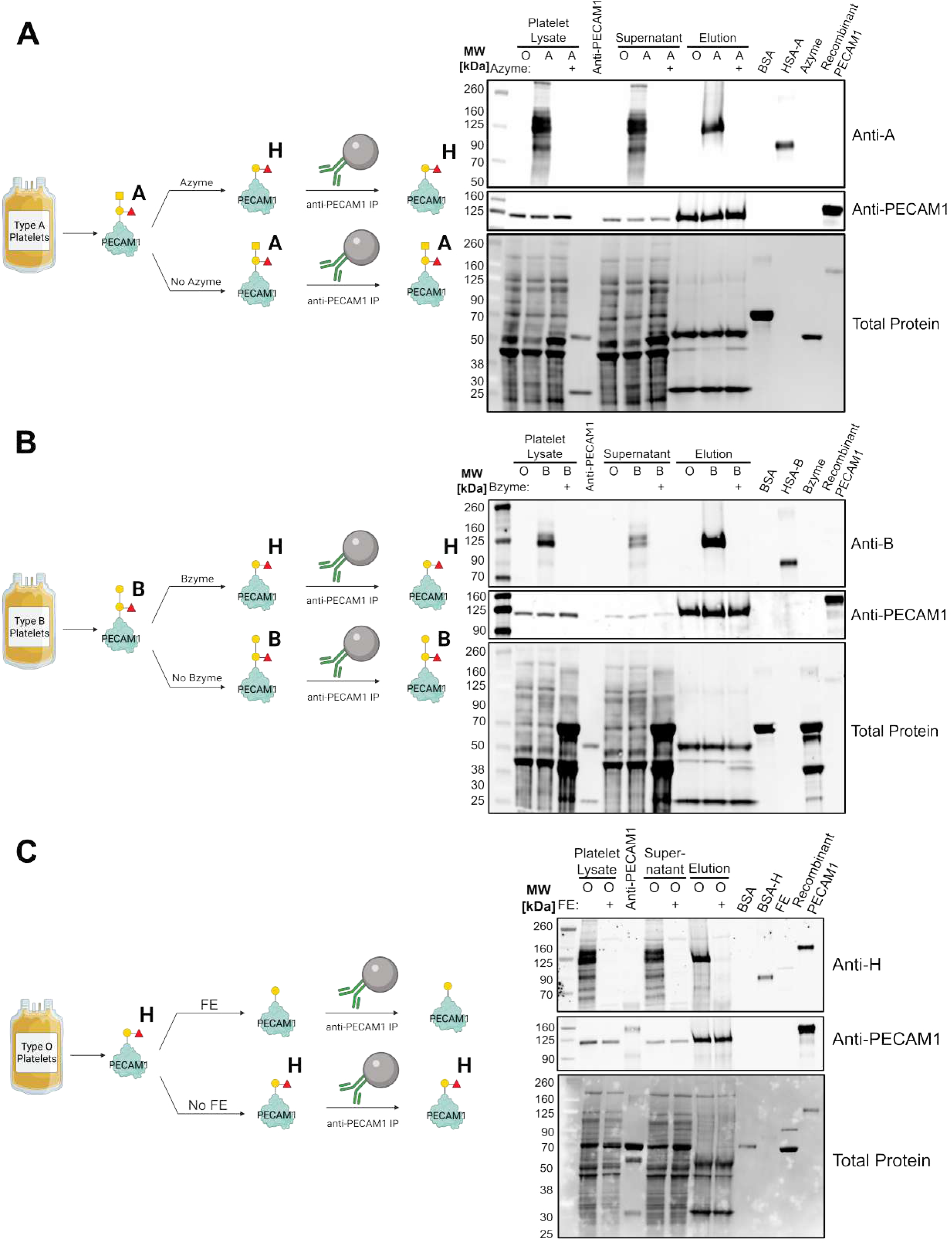
Platelet endothelial cell adhesion molecule (PECAM1, CD31) from human platelets carries ABO(H) antigens. PECAM1 was immunoprecipitated from type A platelets with and without α-*N*-acetylgalactosaminidase (Azyme), type B platelets with and without α-galactosidase (Bzyme) and type O platelets with and without fucosidase (FE) treatment respectively. Immunoprecipitation inputs, supernatants and eluates were analyzed by Western blot with an anti-PECAM1 antibody (Abcam) and anti-A (A), anti-B (B) or anti-H (C). Blots were also incubated in total protein stain. Under reducing conditions, PECAM1 migrates with an apparent molecular weight (MW) of around 125 kDa. In the elution lanes, the band in the anti-PECAM1 blots overlaps with the one in the corresponding anti-A, anti-B or anti-H blot, which do not appear after respective enzyme treatments. Replicates of each experiment using platelets from different donors are shown in the Supplementary Information (**Figure S4**). IP: immunoprecipitation, BSA: bovine serum albumin, HSA-A: human serum albumin chemically modified with the A-antigen, HSA-B: human serum albumin chemically modified with the B-antigen, BSA-H: bovine serum albumin chemically modified with the H-antigen.

Similarly, PECAM1 immunoprecipitated from type B platelets, but not from type O platelets or type B platelet lysate treated with an α-galactosidase (Bzyme) showed reactivity with the anti-B antibody (**Figure 5B**).

Furthermore, H-antigen was detected on PECAM1 from type O platelets, and the reactivity with the anti-H antibody was abolished after incubation with FE (**Figure 5C**).

For each blood type, the experiment was performed in duplicate using platelets from two different donors (**Figure S4**).

We also applied this workflow to other platelet proteins previously reported to carry ABO(H)-antigens, namely platelet glycoprotein (GP) IIb, GPIV and GPV (**Figure S5, Figure S6, Figure S7**), and for each of them our results concur with prior literature.

### Confirmatory Western blot analysis of newly identified platelet ABO(H) antigen carrying glycoproteins

From the pool of proteins not previously shown to carry ABO(H) antigens, P-Selectin (CD62P) was the one with the highest fold change value in the candidate lists from the anti-B (#7) and the anti-H (#3) immunoprecipitations (**Table 1**, **Table 2**). P-Selectin is involved in several of the enriched functions and pathways relevant to hemostasis, blood coagulation and platelet activation.

The presence of ABO(H) antigens was confirmed similarly to PECAM1. The presence of A-antigen on P-Selectin immunoprecipitated from type A platelets, B-antigen on P-Selectin from type B platelets and H-antigen from type O platelets was confirmed by Western blots that showed overlapping bands of P-Selectin and the respective antigen signals (**Figure 6**). Again, the experiments were performed in duplicate for each blood type, using platelets from different donors (**Figure S8**).

**Figure 6.**
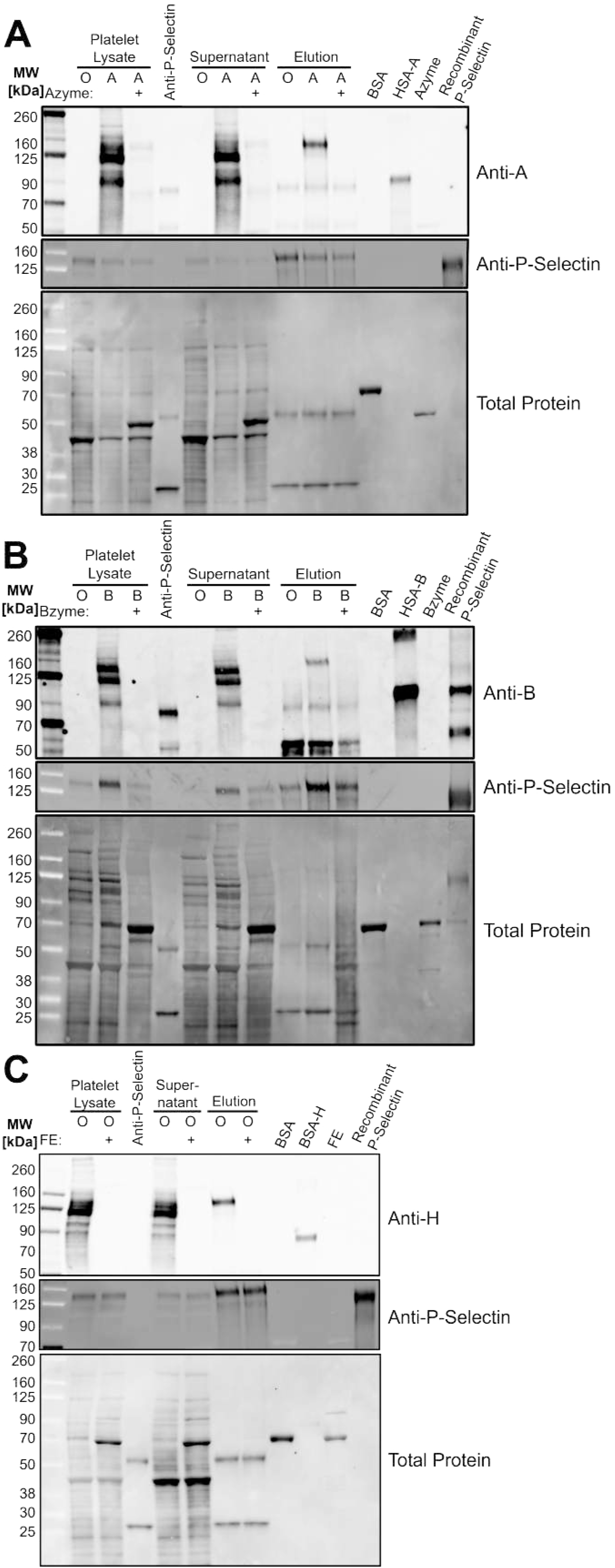
P-Selectin (CD62P) from human platelets carries ABO(H) antigens. P-Selectin was immunoprecipitated from type A platelets with and without α-*N*-acetylgalactosaminidase (Azyme), type B platelets with and without α-galactosidase (Bzyme) and type O platelets with and without fucosidase (FE) treatment respectively. Immunoprecipitation inputs, supernatants and eluates were analyzed by Western blot with anti-P-Selectin antibody (Abcam) and anti-A (A), anti-B (B) or anti-H (C). Blots were also incubated in total protein stain. Under reducing conditions, P-Selectin migrates with an apparent molecular weight (MW) of around 140 kDa. In the elution lanes, the band in the anti-P-Selectin blots overlaps with the one in the corresponding anti-A, anti-B or anti-H blot, which do not appear after respective enzyme treatments. Replicates of each experiment using platelets from different donors are shown in the Supplementary Information (**Figure S8**). IP: immunoprecipitation, BSA: bovine serum albumin, HSA-A: human serum albumin chemically modified with the A-antigen, HSA-B: human serum albumin chemically modified with the B-antigen, BSA-H: bovine serum albumin chemically modified with the H-antigen.

The same workflow was applied to Density-enhanced Phosphatase-1 (DEP1) (**Figure 7**). Here, type O platelet lysate was additionally treated with GTB to convert H-antigens to B-antigens, and its anti-B reactivity was compared with that of untreated type O lysate (**Figure 7B**), mirroring the anti-B immunoprecipitation strategy (**Figure 3A**).

**Figure 7.**
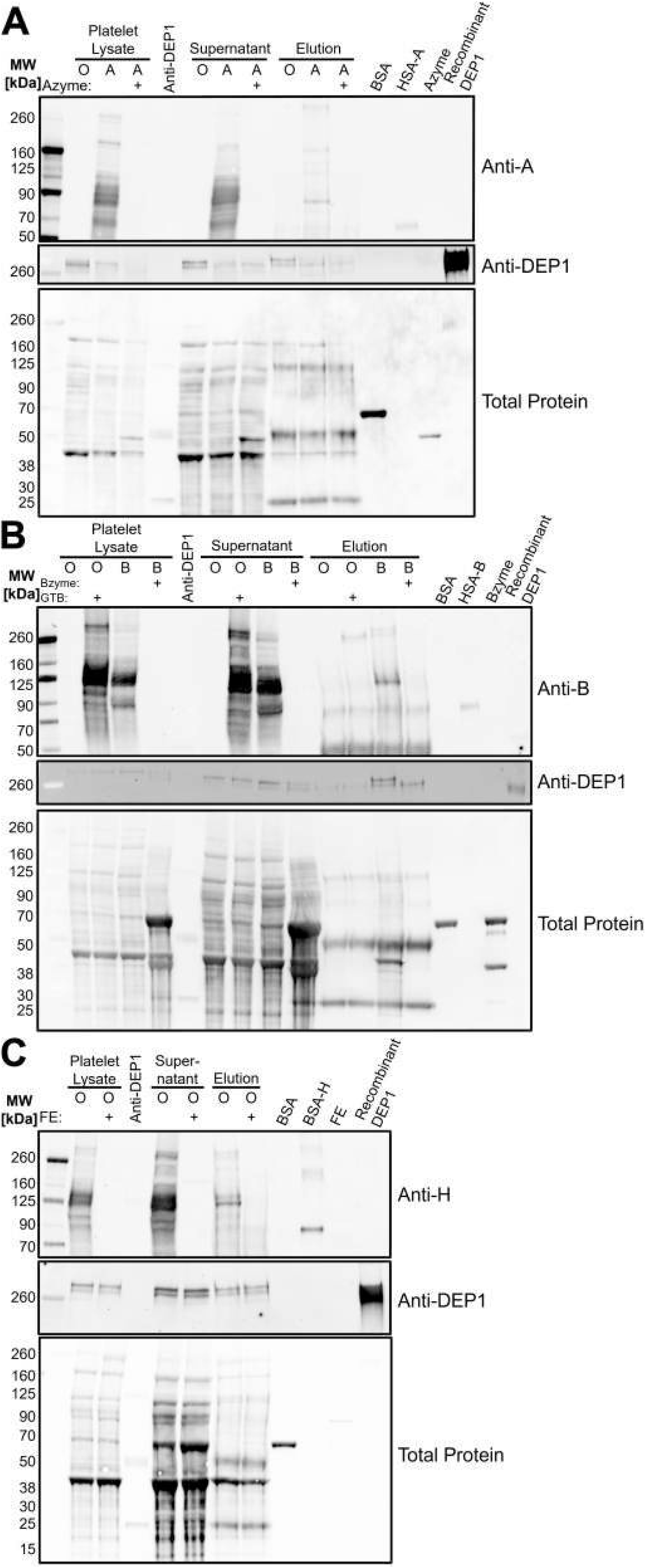
DEP1 (CD148) from human platelets carries ABO(H) antigens. DEP1 was immunoprecipitated from type A platelets with and without α-*N*-acetylgalactosaminidase (Azyme), type B platelets with and without α-galactosidase (Bzyme) and type O platelets with and without ABO glycosyltransferase type B (GTB) or with and without fucosidase (FE) treatment respectively. Immunoprecipitation inputs, supernatants and eluates were analyzed by Western blot with anti-DEP1 antibody (Santa Cruz) and anti-A (A), anti-B (B) or anti-H (C). Blots were also incubated in total protein stain. Under reducing conditions, DEP1 migrates with an apparent molecular weight (MW) of above 260 kDa. In the elution lanes, the band in the anti-DEP1 blots overlaps with the one in the corresponding anti-A, anti-B or anti-H blot, which do not appear after respective enzyme treatments. IP: immunoprecipitation, BSA: bovine serum albumin, HSA-A: human serum albumin chemically modified with the A-antigen, HSA-B: human serum albumin chemically modified with the B-antigen, BSA-H: bovine serum albumin chemically modified with the H-antigen.

Integrin alpha-5 (ITGA5) and Integrin alpha-6 (ITGA6) were also shown to carry ABO(H)-antigens (**Figure S9**, **Figure S10**).

## Discussion

The presence of ABO(H) antigens on platelets has been known since the 1950s and was visualized via confocal fluorescent microscopy in this study (**Figure 1C**).^30^ We hypothesized that ABO(H) antigens are carried on many more platelet glycoproteins than previously demonstrated. Western blot analysis of lysed type O, A, and B platelets (**Figure 1D**) supported this hypothesis.

To understand how ABO(H) antigens might be involved in hemostasis and thrombosis, we generated a list of ABO(H) determinant bearing platelet proteins. To this end, we developed two unbiased and independent novel approaches to isolate H-antigen carrying glycoproteins from type O platelets. Immunoprecipitating these proteins directly using an anti-H reagent identified 323 candidate proteins (**Figure 2**). Immunoprecipitating them after enzymatic conversion of H-antigens to the B-antigen resulted in a list of 661 candidate proteins (**Figure 3**).

Both enrichment strategies depend on the specificity of the reagents used. We considered whether activity of GTB on glycans other than the H-antigen could contribute to false-positive candidates in the anti-B enrichment approach. Even if GTB can accept glycan substrates other than the H-antigen, we used a well-characterized anti-B antibody that is selective for the B-antigen over other glycans.^31^ In addition, the anti-H antibody has been shown not to bind to Lewis antigens. Candidates identified in both the anti-H and anti-B analyses are unlikely to represent Lewis antigen-modified glycoproteins. Although reduction and alkylation steps were introduced before immunoprecipitation to remove bound interaction partners, it is likely that not all candidate proteins carry ABO(H) antigens. A proportion of identifications could reflect co-enrichment of proteins covalently linked to proteins carrying the ABO(H) antigens and appear as false candidates in the data. Furthermore, expired apheresis platelets were used in this study and any change of glycosylation during storage cannot be accounted for.

Taking the data from both experiments into consideration increases confidence in the common candidates. The anti-A and anti-B antibodies used in this study are the same reagents used clinically to determine ABO blood type and we have previously validated their specificities via glycan microarrays, which is also the case for the novel anti-H reagent.^31,32^

The combined data from both approaches used in our study yielded an overlap of 238 proteins. Bioinformatic analysis showed that many of these proteins are involved in hemostasis, blood clotting and platelet functions (**Figure 4**).

To confirm the presence of ABO(H) antigens on selected glycoproteins, we developed an immunoprecipitation and Western blot workflow. Some proteins previously shown in the literature to carry the ABO(H) antigens from the candidate list were verified using this approach (**Figure 5, Figure S4-S7**). Beyond that, the presence of the antigens was shown on several new proteins, such as P-Selectin (**Figure 6**), DEP1 (**Figure 7**), ITGA5 (**Figure S9**) and ITGA6 (**Figure S10**). Validation of further proteins is an ongoing effort in our lab.

P-Selectin, also known as CD62P or GMP-140, is an N-glycosylated protein stored in platelet alpha-granules and endothelial Weibel-Palade bodies and is translocated to the cell surface upon activation, where it mediates initial tethering of leukocytes and platelets during inflammation and thrombosis.^44^ A soluble form (sP-selectin), shed from activated cell surfaces, is used clinically as a marker of platelet and endothelial activation. Genome-wide association studies have repeatedly linked the ABO locus to circulating sP-selectin levels.^45–48^ This association has been reported to be independent of platelet-surface P-selectin expression, suggesting that ABO blood group may influence the cleavage or clearance of P-selectin rather than its production.^46^ Our finding that P-selectin itself carries ABO(H) blood group antigens offers a plausible molecular basis for this genetic association, and suggests that glycosylation-dependent differences in shedding or clearance could link ABO blood type to circulating sP-selectin levels.

Density-enhanced phosphatase-1 (DEP1), also known as CD148, is a receptor-type protein tyrosine phosphatase expressed on platelets, megakaryocytes, endothelial cells, and other hematopoietic lineages.^49^ It is heavily glycosylated and has been established as an essential driver of platelet activation and thrombosis.^50–53^ Recently it has been explored as a candidate target for antithrombotic drug development.^54^ Our identification of ABO(H) antigens on DEP1 extends the repertoire of ABO(H)-carrying platelet proteins to this key intracellular signaling regulator, raising the possibility that blood-group-dependent glycosylation of DEP1 contributes to inter-individual variation in platelet reactivity and thrombotic risk. We also confirmed ABO(H) antigens on Integrin α5 (ITGA5) and Integrin α6 (ITGA6). Integrins are glycosylated heterodimeric adhesion receptors, and they participate in extracellular-matrix interactions. Glycosylation modulates their binding and signaling.^55^

The ABO(H)-antigens on platelet glycoproteins could contribute to the association between ABO blood type and risk for thrombosis and hemorrhage. Glycans can shape protein structure, stability, intermolecular interactions, susceptibility to proteolysis, trafficking, and clearance, and can thereby modulate function and half-life of proteins.^56^ In the context of platelet biology, ABO(H) glycans located in functionally critical regions of receptors or adhesion molecules may affect platelet adhesion, activation, signaling, or turnover. The detailed mechanisms by which ABO(H) antigens might contribute to these attributes are subject of ongoing work in our lab.

Earlier experiments investigating the expression of ABO(H) antigens often depended on lectins or antibodies with limited specificity. HPA was previously used to isolate glycoproteins carrying A-antigen from human kidney tissue, and proteins were identified via mass spectrometry after SDS-PAGE and tryptic in-gel digest.^57^ Some proteins identified in that study belong to the proteins previously shown to carry ABO(H) antigens. Furthermore, ITGA5 and ITGA6, confirmed to be modified with ABO(H) antigens in our study, were identified in that analysis, as well as other candidates that we did not verify by immunoprecipitation and Western blot. However, HPA has a broader glycan-binding specificity than the antibodies used in this study, and that analysis was restricted to selected gel pieces instead of a comprehensive approach.^31^ By contrast, the two specific workflows developed here, combined with independent Western blot confirmation, provide a more broadly applicable and rigorous approach to define the ABO(H) glycoproteome.

We identified hemostatically relevant carriers of ABO(H) antigens, which were not previously shown to carry these antigens. This may uncover new aspects of the biology underlying the most important genotype associated with venous thromboembolism. The workflows we developed can be adapted to other biological samples, including plasma, red blood cells, endothelial cells and tissues, to map ABO(H)-carrying glycoproteins across the human body and understand their roles in physiological and pathological conditions.

## Acknowledgments

We gratefully acknowledge the measurement of TMT18 proteomics samples by the Thermo Fisher Scientific Center for Multiplexed Proteomics at Harvard Medical School (https://tcmp.hms.harvard.edu). Many thanks to Shaun Snyder for excellent lab management. This work was supported by NIH NHLBI K99HL156029, NIH NHLBI P01HL171803, NIH NHLBI R00HL177820, an International Society on Thrombosis and Haemostasis Fundamental Research Career Development Award, a Brigham Research Institute Microgrant, and a Brigham and Women’s Hospital Goldberg Scholarship Award. PH was funded by the German Research Foundation (Deutsche Forschungsgemeinschaft) -project number 562449966.

## Authorship Contributions

The research was designed by PH and MAH. The research and the data analysis were performed by PH, KR, BC and AG. KHT provided critical input for the experimental design. EKCT and RDC contributed a vital new reagent (anti-H). PH and MAH wrote the manuscript. All authors participated sufficiently in this work, revised the manuscript and approved its final version.

## Conflict of Interest Statement

The authors have no conflicts of interest.

## Footnotes

ii Gene symbols, names and cluster of differentiation (CD) designations of proteins carrying ABO(H) antigens are in **Table S1**.

## Notes

### Competing Interest Statement

The authors have declared no competing interest.

## References

1. Perez-Riverol Y, Bandla C, Kundu DJ, et al. The PRIDE database at 20 years: 2025 update. Nucleic Acids Res. 2025;53(D1):D543–D553. doi:10.1093/nar/gkae1011

2. Mensah GA, Fuster V, Murray CJL, et al. Global Burden of Cardiovascular Diseases and Risks, 1990-2022. *Journal of the American College of Cardiology*. 2023;82(25):2350-2473. doi:10.1016/j.jacc.2023.11.007

3. Latif RK, Clifford SP, Baker JA, et al. Traumatic hemorrhage and chain of survival. Scand J Trauma Resusc Emerg Med. 2023;31:25. doi:10.1186/s13049-023-01088-8

4. Mehic D, Hofer S, Jungbauer C, et al. Association of ABO blood group with bleeding severity in patients with bleeding of unknown cause. Blood Adv. 2020;4(20):5157–5164. doi:10.1182/bloodadvances.2020002452

5. Hamed M, Lampmann T, Salemdawod A, et al. Correlation between Blood Type 0 and Risk of Chronic Subdural Hematoma Recurrence: A Single Center Retrospective Cohort Study. Brain Sci. 2023;13(4):567. doi:10.3390/brainsci13040567

6. Wu O, Bayoumi N, Vickers MA, Clark P. ABO(H) blood groups and vascular disease: a systematic review and meta-analysis. Journal of Thrombosis and Haemostasis. 2008;6(1):62–69. doi:10.1111/j.1538-7836.2007.02818.x

7. Vasan SK, Rostgaard K, Majeed A, et al. ABO Blood Group and Risk of Thromboembolic and Arterial Disease. Circulation. Published online April 2016. doi:10.1161/CIRCULATIONAHA.115.017563

8. Morelli VM, Visser MCHD, Vos HL, Bertina RM, Rosendaal FR. ABO blood group genotypes and the risk of venous thrombosis: effect of factor V Leiden. Journal of Thrombosis and Haemostasis. 2005;3(1):183–185. doi:10.1111/j.1538-7836.2004.01071.x

9. Manderstedt E, Halldén C, Lind-Halldén C, et al. Thrombotic risk determined by ABO, F8, and VWF variants in a population-based cohort study. Research and Practice in Thrombosis and Haemostasis. 2025;9(4). doi:10.1016/j.rpth.2025.102875

10. Dentali F, Sironi AP, Ageno W, et al. Non-O blood type is the commonest genetic risk factor for VTE: results from a meta-analysis of the literature. Semin Thromb Hemost. 2012;38(5):535–548. doi:10.1055/s-0032-1315758

11. Varki A, Cummings RD, Esko JD, et al., eds. Essentials of Glycobiology. 4th ed. Cold Spring Harbor Laboratory Press; 2022. Accessed January 18, 2025. http://www.ncbi.nlm.nih.gov/books/NBK579918/

12. Jajosky RP, Wu SC, Zheng L, et al. ABO blood group antigens and differential glycan expression: Perspective on the evolution of common human enzyme deficiencies. iScience. 2023;26(1):105798. doi:10.1016/j.isci.2022.105798

13. Patenaude SI, Seto NOL, Borisova SN, et al. The structural basis for specificity in human ABO(H) blood group biosynthesis. Nat Struct Mol Biol. 2002;9(9):9. doi:10.1038/nsb832

14. LaPelusa A, Dave HD. Physiology, Hemostasis. In: StatPearls. StatPearls Publishing; 2024. Accessed November 7, 2024. http://www.ncbi.nlm.nih.gov/books/NBK545263/

15. O’Donnell J, Laffan MA. The relationship between ABO histo-blood group, factor VIII and von Willebrand factor. Transfusion Medicine. 2001;11(4):343–351. doi:10.1046/j.1365-3148.2001.00315.x

16. Kremers RMW, Mohamed ABO, Pelkmans L, et al. Thrombin Generating Capacity and Phenotypic Association in ABO Blood Groups. PLOS ONE. 2015;10(10):e0141491. doi:10.1371/journal.pone.0141491

17. Song J, Chen F, Campos M, et al. Quantitative Influence of ABO Blood Groups on Factor VIII and Its Ratio to von Willebrand Factor, Novel Observations from an ARIC Study of 11,673 Subjects. PLOS ONE. 2015;10(8):e0132626. doi:10.1371/journal.pone.0132626

18. Souto JC, Almasy L, Muñiz-Diaz E, et al. Functional Effects of the ABO Locus Polymorphism on Plasma Levels of von Willebrand Factor, Factor VIII, and Activated Partial Thromboplastin Time. *Arteriosclerosis*, Thrombosis, and Vascular Biology. 2000;20(8):2024–2028. doi:10.1161/01.ATV.20.8.2024

19. Ward SE, O’Sullivan JM, O’Donnell JS. The relationship between ABO blood group, von Willebrand factor, and primary hemostasis. Blood. 2020;136(25):2864–2874. doi:10.1182/blood.2020005843

20. Pujol-Moix N, Martinez-Perez A, Sabater-Lleal M, et al. Influence of ABO Locus on PFA-100 Collagen-ADP Closure Time Is Not Totally Dependent on the Von Willebrand Factor. Results of a GWAS on GAIT-2 Project Phenotypes. IJMS. 2019;20(13):3221. doi:10.3390/ijms20133221

21. Dunne E, Qi QM, Shaqfeh ES, et al. Blood group alters platelet binding kinetics to von Willebrand factor and consequently platelet function. Blood. 2019;133(12):1371–1377. doi:10.1182/blood-2018-06-855528

22. Comprehensive analysis of platelet glycoprotein Ibα ectodomain glycosylation. Journal of Thrombosis and Haemostasis. 2023;21(4):995–1009. doi:10.1016/j.jtha.2023.01.009

23. S S, V K, C ME. Blood group A and B determinants are expressed on platelet glycoproteins IIa, IIIa, and Ib. Thrombosis and haemostasis. 1991;65(2). Accessed November 5, 2024. https://pubmed.ncbi.nlm.nih.gov/1711246/

24. Br C, Jt E, Mj H, Jp K, Rh A. Blood group A and B antigens are strongly expressed on platelets of some individuals. Blood. 2000;96(4). Accessed November 5, 2024. https://pubmed.ncbi.nlm.nih.gov/10942408/

25. D S, M H, L R, J K, H W. Evidence for an expression of blood group A antigen on platelet glycoproteins IV and V. *Transfusion medicine (Oxford*, England). 1996;6(3). doi:10.1111/j.1365-3148.1996.tb00075.x

26. T M, K T, T M. Structures of the asparagine-linked oligosaccharide chains of human von Willebrand factor. Occurrence of blood group A, B, and H(O) structures. The Journal of biological chemistry. 1992;267(13). Accessed November 5, 2024. https://pubmed.ncbi.nlm.nih.gov/1577715/

27. T H, K F, Pc E, et al. Comparative study of the sugar chains of factor VIII purified from human plasma and from the culture media of recombinant baby hamster kidney cells. The Journal of biological chemistry. 1992;267(12). Accessed November 5, 2024. https://pubmed.ncbi.nlm.nih.gov/1569060/

28. Matsui T, Fujimura Y, Nishida S, Titani K. Human plasma alpha 2-macroglobulin and von Willebrand factor possess covalently linked ABO(H) blood group antigens in subjects with corresponding ABO phenotype. Blood. 1993;82(2):663–668.

29. Katherine H Tiemeyer, Akua A Appah-Sampong, Marie A Hollenhorst. Western blot detection of blood group A and B antigens. Methods in Molecular Biology. Published online In Press.

30. Gurevitch J, Nelken D. ABO Groups in Blood Platelets. Nature. 1954;173(4399):356–356. doi:10.1038/173356a0

31. Hamm P, Mehta AY, Charon KM, et al. Glycan-binding specificities of anti-ABO(H) antibodies and lectins. Transfusion. 2026;66(1):49–55. doi:10.1111/trf.70027

32. Tulin EKC, Muerner L, McKitrick TR, et al. Blood group O expression in normal tissues and tumors. The FEBS Journal. n/a(n/a). doi:10.1111/febs.70172

33. Tiemeyer KH, Appah-Sampong AA, Hollenhorst MA. Western Blot Detection of Blood Group A and B Antigens. In: Stowell SR, Arthur CM, eds. Methods in Transfusion Medicine. Springer US; 2026:751–760. doi:10.1007/978-1-0716-5376-0_44

34. The UniProt Consortium. UniProt: the Universal Protein Knowledgebase in 2025. Nucleic Acids Res. 2025;53(D1):D609–D617. doi:10.1093/nar/gkae1010

35. Elias JE, Gygi SP. Target-decoy search strategy for increased confidence in large-scale protein identifications by mass spectrometry. Nat Methods. 2007;4(3):207–214. doi:10.1038/nmeth1019

36. Rad R, Li J, Mintseris J, O’Connell J, Gygi SP, Schweppe DK. Improved Monoisotopic Mass Estimation for Deeper Proteome Coverage. J Proteome Res. 2021;20(1):591–598. doi:10.1021/acs.jproteome.0c00563

37. Eng JK, Jahan TA, Hoopmann MR. Comet: an open-source MS/MS sequence database search tool. Proteomics. 2013;13(1):22–24. doi:10.1002/pmic.201200439

38. Kelton JG, Smith JW, Horsewood P, et al. ABH antigens on human platelets: Expression on the glycosyl phosphatidylinositol-anchored protein CD109. Journal of Laboratory and Clinical Medicine. 1998;132(2):142–148. doi:10.1016/S0022-2143(98)90009-9

39. Boyanova D, Nilla S, Birschmann I, Dandekar T, Dittrich M. *PlateletWeb*: a systems biologic analysis of signaling networks in human platelets. Blood. 2012;119(3):e22–e34. doi:10.1182/blood-2011-10-387308

40. Ashburner M, Ball CA, Blake JA, et al. Gene ontology: tool for the unification of biology. The Gene Ontology Consortium. Nat Genet. 2000;25(1):25–29. doi:10.1038/75556

41. Kanehisa M, Goto S. KEGG: Kyoto Encyclopedia of Genes and Genomes. Nucleic Acids Res. 2000;28(1):27–30. doi:10.1093/nar/28.1.27

42. Milacic M, Beavers D, Conley P, et al. The Reactome Pathway Knowledgebase 2024. Nucleic Acids Res. 2024;52(D1):D672–D678. doi:10.1093/nar/gkad1025

43. Curtis BR, Edwards JT, Hessner MJ, Klein JP, Aster RH. Blood group A and B antigens are strongly expressed on platelets of some individuals. Blood. 2000;96(4):1574–1581.

44. Ghoshal P, Rajendran M, Odo N, Ikuta T. Glycosylation Inhibitors Efficiently Inhibit P-Selectin-Mediated Cell Adhesion to Endothelial Cells. PLoS One. 2014;9(6):e99363. doi:10.1371/journal.pone.0099363

45. Chen Y, Zhuo X, Lin Y, et al. Association of ABO blood group with P-selectin levels in Chinese Han healthy volunteers. Transfusion. 2015;55(11):2759–2765. doi:10.1111/trf.13212

46. Barbalic M, Dupuis J, Dehghan A, et al. Large-scale genomic studies reveal central role of ABO in sP-selectin and sICAM-1 levels. Hum Mol Genet. 2010;19(9):1863–1872. doi:10.1093/hmg/ddq061

47. Kiechl S, Paré G, Barbalic M, et al. Association of variation at the ABO locus with circulating levels of soluble intercellular adhesion molecule-1, soluble P-selectin, and soluble E-selectin: a meta-analysis. Circ Cardiovasc Genet. 2011;4(6):681–686. doi:10.1161/CIRCGENETICS.111.960682

48. Zhang W, Xu Q, Zhuang Y, Chen Y. Novel association of soluble intercellular adhesion molecule 1 and soluble P-selectin with the ABO blood group in a Chinese population. Exp Ther Med. 2016;12(2):909–914. doi:10.3892/etm.2016.3347

49. de la Fuente-García MA, Nicolás JM, Freed JH, et al. CD148 is a membrane protein tyrosine phosphatase present in all hematopoietic lineages and is involved in signal transduction on lymphocytes. Blood. 1998;91(8):2800–2809.

50. Senis YA, Tomlinson MG, Ellison S, et al. The tyrosine phosphatase CD148 is an essential positive regulator of platelet activation and thrombosis. Blood. 2009;113(20):4942–4954. doi:10.1182/blood-2008-08-174318

51. Ellison S, Mori J, Barr AJ, Senis YA. CD148 enhances platelet responsiveness to collagen by maintaining a pool of active Src family kinases. J Thromb Haemost. 2010;8(7):1575–1583. doi:10.1111/j.1538-7836.2010.03865.x

52. Mori J, Wang YJ, Ellison S, et al. Dominant role of the protein-tyrosine phosphatase CD148 in regulating platelet activation relative to protein-tyrosine phosphatase-1B. Arterioscler Thromb Vasc Biol. 2012;32(12):2956–2965. doi:10.1161/ATVBAHA.112.300447

53. Marconi C, Di Buduo CA, LeVine K, et al. Loss-of-function mutations in PTPRJ cause a new form of inherited thrombocytopenia. Blood. 2019;133(12):1346–1357. doi:10.1182/blood-2018-07-859496

54. El Badaoui L, Jurcevic S, Senis YA, Barr AJ. Targeting CD148 for Antithrombotic Therapy: Functional and Molecular Evaluation of AKB-9778. Pharmacol Res Perspect. 2026;14(4):e70301. doi:10.1002/prp2.70301

55. Gu J, Isaji T, Sato Y, Kariya Y, Fukuda T. Importance of N-Glycosylation on a5b1 Integrin for Its Biological Functions.

56. Varki A. Biological roles of glycans. Glycobiology. 2017;27(1):3–49. doi:10.1093/glycob/cww086

57. Tasaki M, Yoshida Y, Miyamoto M, et al. Identification and Characterization of Major Proteins Carrying ABO Blood Group Antigens in the Human Kidney. Transplantation. 2009;87(8):1125–1133. doi:10.1097/TP.0b013e31819e0054

58. Neelamegham S, Aoki-Kinoshita K, Bolton E, et al. Updates to the Symbol Nomenclature for Glycans guidelines. Glycobiology. 2019;29(9):620–624. doi:10.1093/glycob/cwz045

