## Supplemental Information for "Complementary Affinity Proteomics Reveals Broad Repertoire of Platelet Proteins Modified by ABO(H) Blood Group Antigens"

*Correspondence to be addressed to: Dr. Marie Hollenhorst, Harvard Institutes of Medicine, 4 Blackfan St, 02115, Boston, MA, USA; Phone: 617-525-4957, Email: mhollenhorst@bwh.harvard.edu

- Mass spectrometry data analysis ... 8
- Protein Enrichment Analysis. ... 9
- Treatment of type A platelet lysates with α-N-acetylgalactosaminidase (Azyme). ... 9
- Treatment of type B platelet lysates with α-galactosidase (Bzyme) ... 10
- PECAM1 (CD31) immunoprecipitation from platelet lysates. ... 10
- GPIIb (CD41) immunoprecipitation from platelet lysates. ... 10
- GPIV (CD36) immunoprecipitation from platelet lysates. ... 11
- GPV (CD42d) immunoprecipitation from platelet lysates. ... 11
- P-Selectin (CD62P) immunoprecipitation from platelet lysates. ... 11
- DEP-1 (CD148) immunoprecipitation from platelet lysates. ... 12
- ITGA5 (CD49e) immunoprecipitation from platelet lysates ... 12
- ITGA6 (CD49f) immunoprecipitation from platelet lysates ... 13

Supplemental Figures ... 14

Supplemental Tables ... 23

Supplemental References ... 23

### Supplemental Materials and Methods

#### Key resources table.

| REAGENT or RESOURCE | SOURCE | IDENTIFIER | NOTES |
| --- | --- | --- | --- |
| Antibodies | | | |
| IRDye 800CW goat anti-mouse IgM (µ chain specific) | LI-COR | P/N: 926-32280<br>RRID: AB_2814916 | WB 1:10,000 |
| Goat anti-Mouse IgM Heavy Chain Secondary Antibody, Alexa Fluor 647 | ThermoFisher Scientific | Cat# A-21238<br>RRID: AB_2535807 | IF 1:500 |
| Anti-A BioClone | Ortho-Clinical Diagnostics | Cat# 23-287-450<br>RRID: AB_3665187 | IF, WB 1:10 |
| Anti-B BioClone | Ortho-Clinical Diagnostics | Cat# 23-287-451<br>RRID: AB_2909591 | IF, WB 1:10 |
| Donkey Anti-Rat IgG, Cy3, Species Adsorbed | Sigma Aldrich | Cat# AP189C<br>RRID: AB_92645 | IF 1:500 |
| Human CD31/PECAM-1 antibody | R&D Systems | Cat# BBA7<br>RRID: AB_356960 | IP 1:20 |
| Anti-CD31 antibody [EPR3094] | Abcam | Cat# ab76533<br>RRID: AB_1523298 | WB 1:10,000 |
| StarBright blue 700 goat anti-rabbit IgG | Bio-Rad | Cat# 12004161<br>RRID: AB_2721073 | WB 1:2,500 |
| StarBright blue 700 goat anti-mouse IgG | Bio-Rad | Cat# 12004159<br>RRID: AB_2884948 | WB 1:2,500 |
| CD41 antibody (M148) | Novus Biologicals | Cat# NB100-2614<br>RRID:AB_10000658 | IP 1:40 |

| | | | |
|---|---|---|---|
| Anti-CD41 antibody [EPR4330] | Abcam | Cat# ab134131<br>RRID:AB_2904562 | WB 1:5,000 |
| CD36 antibody (FA6-152) | Novus Biologicals | Cat# NB600-1423<br>RRID: AB_789115 | IP 1:62.5 |
| Anti-CD36 antibody [EPR6573] | Abcam | Cat# ab133625<br>RRID: AB_2716564 | WB 1:2,000 |
| Anti-CD42d/GP5 antibody | Abcam | Cat# ab233513<br>RRID: AB_3718573 | IP 1:100<br>WB 1:500 |
| Anti-integrin alpha 5 antibody [EPR7854] | Abcam | Cat# ab150361<br>RRID: AB_2631309 | IP 1:45 |
| Integrin alpha-5 polyclonal antibody | ProteinTech | Cat# 10569-1-AP<br>RRID: AB_2130060 | WB 1:2,000 |
| DEP-1/CD148 antibody (143-41) | SantaCruz | Cat# sc-21761<br>RRID:AB_626913 | IP 1:30 |
| Integrin α6/ITGA6/CD49f antibody (BQ16) | SantaCruz | Cat# sc-13542<br>RRID: AB_668054 | IP 1:10 |
| Anti-Integrin alpha 6 antibody [EPR18124] | Abcam | Cat# ab181551<br>RRID: AB_2927695 | WB 1:2,000 |
| Anti-CD62P antibody [EPR2146(2)] | Abcam | Cat# ab182135<br>RRID: AB_3714643 | IP 1:25<br>WB 1:10,000 |
| IRDye 680 goat anti-rat IgG | LI-COR | P/N: 926-68076<br>RRID: AB_1850020 | WB 1:10,000 |
| VRDye 549 goat anti-rabbit IgG | LI-COR | P/N: 926-54020<br>RRID: AB_3714644 | WB 1:14,000 |
| Biological Samples | | | |
| Expired human apheresis platelets | Bloodworks Northwest | Cat# 2965-02 | |
| Expired human apheresis platelets | Brigham and Women’s Hospital blood bank | | |
| Enzymes | | | |
| Thrombin | Sigma Aldrich | Cat# 605195 | Platelet activation: 0.5 U/mL |
| FucosEXO, “FE” | Genovis | Cat# G1-FM1-020 | His-tagged fucosidases recombinantly expressed in *E. coli*. Enzymatic treatment: 0.5 U/ug platelet lysate |
| Recombinant human blood group B transferase, “GTB” | R&D Systems | Cat# 6824-GT-020 | Enzymatic labelling: 12.5 ug/mL |
| Trypsin Gold, Mass Spectrometry Grade | Promega | Cat# V5280 | Digestion: protease to protein ratio of 1:50 |
| GalNAcEXO, “Azyme” | Genovis | Cat# G1-NA1-020 | exo-α-N-acetylgalactosaminidase. Enzymatic treatment: 0.25 U/ug platelet lysate |
| α-Galactosidase from green coffee beans, “Bzyme” | Millipore Sigma | Cat# G8507-50UN | Enzymatic treatment: 0.01 U/μg platelet lysate |
| Microscopy | | | |
| Paraformaldehyde | ThermoFisher Scientific | Cat# J61899.AK | |
| Cover glasses, 12 mm diameter | ThermoFisher Scientific | Cat# 633029 | |
| Triton X-100 | Sigma Aldrich | Cat# 1086431000 | |

| | | | |
|---|---|---|---|
| Phalloidin-FITC | Abcam | Cat# ab235137 | IF 1:1000 |
| ProLong Gold | ThermoFisher Scientific | Cat# P36930 | |
| Immunoprecipitation from Type O Platelet Lysates | | | |
| RIPA lysis and extraction buffer | ThermoFisher Scientific | Cat# 89901 | |
| UDP-α-D-Galactose, disodium salt | Millipore Sigma | Cat# 670111-50MG | Enzymatic labelling: 1.5 mM |
| HEPES | Millipore Sigma | Cat# H4034-500G | |
| HEPES sodium salt, 99% | ThermoFisher Scientific | Cat# 215005000 | |
| Manganese(II) chloride 1 M in aqueous solution | VWR | Cat# AAJ63150-AD | Enzymatic labelling: 5 mM |
| Zeba spin desalting columns, 7K MWCO, 5 mL | ThermoFisher Scientific | Cat# 89892 | |
| Dynabeads rat anti-mouse IgM | Invitrogen | Cat# 11039D | |
| Dynabeads sheep anti-rat IgG | Invitrogen | Cat# 11035 | |
| TMTpro 18-plex label reagents | Thermo Fisher Scientific | Cat# A52045 | |
| Corning cell culture phosphate buffered saline (1X) | Fisher Scientific | Cat# MT21040CV | |
| TRIS HCl (tris(hydroxymethyl)aminomethane hydrochloride), proteomics grade | VWR | Cat# 97063-754 | |
| Tween 20 | Millipore Sigma | Cat# P9416-50ML | |
| XT MOPS running buffer | Bio-Rad | Cat# 1610788 | |
| Candidate Glycoprotein Immunoprecipitation and Verification | | | |
| Dynabeads protein A for immunoprecipitation | ThermoFisher Scientific | Cat# 10001D | |
| Dynabeads protein G for immunoprecipitation | ThermoFisher Scientific | Cat# 10003D | |
| Invitrogen DynaMag-2 magnet | ThermoFisher Scientific | Car# 12-321-D | |
| Sodium phosphate monobasic monohydrate | Millipore Sigma | Cat# S9638-500G | |
| Sodium phosphate dibasic | Millipore Sigma | Cat# S9763-500G | |
| Bovine serum albumin (BSA) | ThermoFisher Scientific | Cat# 23209 | |
| Blood group A-HSA (6 atom spacer) | Dextra | Cat# NGP9305 | |
| Blood group B-HSA (6 atom spacer) | Dextra | Cat# NGP9323 | |
| Blood group H-BSA (15 atom spacer) | Dextra | Cat# NGP6205 | |
| Recombinant human CD31/PECAM-1 Fc chimera protein, CF | R&D Systems | Cat# 8636-PC | |
| Recombinant human CD36/SR-B3 Fc chimera protein, CF | R&D Systems | Cat# 1955-CD-050 | |
| Recombinant Human P-Selectin/CD62P Protein, CF | R&D Systems | Cat# ADP3 | |
| 4–12% Criterion XT Bis-Tris protein gel, 18 well, 30 µl | Bio-Rad | Cat# 3450124 | |
| Nitrocellulose membrane, roll, 0.45 µm, 30 cm x 3.5 m | Bio-Rad | Cat# 1620115 | |
| Intercept (PBS) blocking buffer | LI-COR | P/N: 927-70001 | |

| | | | |
|---|---|---|---|
| XT Tricine buffer | Bio-Rad | Cat# 1610790 | |
| Chameleon duo pre-stained protein ladder | LI-COR | P/N: 92860000 | |
| Pierce BCA protein assay kit, 1000 mL | Thermo Fisher Scientific | Cat# 23225<br>Lot# YJ375832 | |
| 4–12% Criterion XT Bis-Tris protein gel, 12+2 well, 45 µl | Bio-Rad | Cat# 3450123 | |
| 4–12% Criterion XT Bis-Tris protein gel, 18 well, 30 µl | Bio-Rad | Cat# 3450124 | |
| 3-8% Criterion XT precast Tris-acetate gel, 12+2 well, 45 µl | Bio-Rad | Cat#3450129 | |
| 3–8% Criterion XT Tris-acetate protein gel, 18 well, 30 µl | Bio-Rad | Cat# 3450130 | |
| 4x Laemmli sample buffer | Bio-Rad | Cat# 1610747 | |
| 2-Mercaptoethanol | Bio-Rad | Cat# 1610710 | |
| Criterion gel electrophoresis cell | Bio-Rad | Cat#1656001 | |
| Revert 520 total protein stain | LI-COR | P/N: 926-10021 | |
| Revert 700 total protein stain | LI-COR | P/N: 926-11011 | |
| cOmplete protease inhibitor cocktail Roche | Sigma Aldrich | Cat# 4693116001 | |
| Trans-Blot turbo transfer system | Bio-Rad | Cat# 1704150 | |
| ChemiDoc MP imaging system | Bio-Rad | Cat# 12003154 | |
| Deposited Data | | | |
| MS proteomics | PRIDE | PXD087418 | access token: Abh0toScgZ0j |
| Western blot full images | Harvard Dataverse | https://dataverse.harvard.edu/previewurl.xhtml?token=aadf7db4-bc12-4528-b4be-36c33c4d155c | |

*Note: RRIDs obtained from antibodyregistry.org, [November 4, 2024]*[1]

#### Apheresis platelet donor ABO blood grouping.

Donor ABO blood group was determined at Bloodworks Northwest for platelets obtained from that facility or at Rhode Island Blood Center for platelets obtained from the Brigham and Women’s Hospital blood bank following the standard operating procedure for donor ABO blood group determination. Forward and reverse types were determined.

#### Immunofluorescent staining and microscopy of apheresis platelets.

Apheresis platelets were diluted in phosphate-buffered saline (PBS) to a concentration of $1*10^7$ platelets/mL.[2] Thrombin was added to a final concentration of 0.5 U/mL. Cover glasses (12 mm diameter) were placed in a 24-well plate and 400 µL of the platelet dilution were incubated on each slide for 30 min at room temperature (RT). Cells were fixed for 10 min using 2% paraformaldehyde (PFA). The cells were rinsed 3 times with PBS and then permeabilized for 1 min with 0.02% Triton X-100 in PBS. After 3 washes with PBS and 30 min blocking with 1% bovine serum albumin (BSA) in PBS, the platelets were incubated with the primary antibodies, diluted in 1% BSA, for 1 h at RT.

An anti-H antibody developed by Tulin et al.[3] was used for the detection of H antigen at a final concentration of 10 µg/mL. Anti-A and anti-B antibodies were used in a 1:10 dilution. After 3 washes with PBS, the cells were incubated with the secondary antibodies and phalloidin-FITC (1:1000) in 1% BSA for 1 h at RT. Anti-H was detected with anti-rat Cy3 (1:500), while anti-A and anti-B were detected with anti-mouse IgM Alexa Fluor 647 (1:500). The cover glasses were washed 3 times with PBS and were mounted onto microscopy slides with ProLong Gold. They were left to dry in the dark overnight and imaged using a Leica Stellaris confocal microscope with a 100x objective.

#### Lysis of human platelets.

Expired apheresis platelet bags were obtained from Bloodworks Northwest or the Brigham and Women’s Hospital blood bank and were maintained at RT on a shaker.

The entire volume of a bag of apheresis platelets (typically around 250 mL) was transferred to a 500 mL flask and softly swirled until the platelets were evenly suspended. Platelet suspensions (50 mL volume) were then transferred to 50 mL centrifuge tubes and pelleted by centrifugation at 1600*g* for 20 min at 4 °C. The supernatant was removed, and platelets were washed with cold (4 °C) PBS. After resuspension, platelets were pelleted once more at 1600*g* for 20 min at 4 °C. Platelet pellets were then resuspended in radio-immunoprecipitation assay (RIPA) lysis buffer (5 mL) and incubated for 30 min on ice. After centrifugation at 4000*g* for 30 min at 4 °C the supernatants (lysates) were transferred to 1.5 mL tubes. Total protein concentration was measured using a Pierce bicinchoninic acid (BCA) assay. In a typical experiment, starting with 50 mL of platelet suspension from a bag of apheresis platelets resulted in around 100 mg of protein (5 mL of platelet lysate at approximately 20 mg/mL). Lysates were stored at -80 °C.

#### Reduction and alkylation of platelet lysates.

Tris(2-carboxyethyl)phosphine (TCEP) was added to platelet lysate to a final concentration of 20 mM and 2-chloroacetamide (CAA) was added to a final concentration of 80 mM. The pH was adjusted to ~8 by adding 1 M Tris pH 8.2. The mixture was incubated in the dark for 1 h. The resulting precipitate was separated by centrifugation at 4 °C, dissolved in 500 µL of 2.5% SDS and 8 M urea in 100 mM Tris, pH 8.2 and recombined with the supernatant.

The samples were then buffer exchanged to PBS by Zeba spin desalting columns, 7K MWCO (molecular weight cut off), 5 mL following the manufacturer’s protocol. Total protein concentration was measured using BCA assay following the manufacturer’s protocol.

#### Treatment of type O platelet lysates with fucosidases (FE).

Type O platelet lysate was treated with fucosidases (FucosEXO, FE) for hydrolysis of α1-2, α1-3 and α1-4-linked fucose (Fuc) from glycans. The platelet lysate was incubated in a reaction mixture with 4.77 mM Tris, pH 7.4, 0.5 U/µg total platelet protein FE and MilliQ ultrapure water to reach a total reaction volume of 175 µL at 37 °C, overnight. A control sample without FE was prepared.

#### Enrichment of H antigen carrying glycoproteins from type O platelet lysates.

Reduced and alkylated type O platelet lysates treated with and without FE as described above were buffer exchanged into 50 mM HEPES, pH 6.5 using 5 mL Zeba spin desalting columns, 7K MWCO, following the manufacturer’s protocol.

100 µL sheep anti-rat IgG Dynabeads were washed thrice with 1 mL PBS. Platelet lysates were added to the washed beads and rotated end-over-end for 1 h at 4 °C. Beads were magnetized for 2 min at RT. The supernatant was collected, and the beads were discarded. BCA assay was used to measure the total protein concentrations of the supernatants.

The anti-H antibody developed by Tulin et al.[3] was used for H antigen glycoprotein enrichment. Enrichment was completed in triplicate using samples containing 400 µg total protein and 10 µg of anti-H antibody. The platelet lysate-antibody mixture was diluted in PBS-T (0.02% Tween 20) to a final volume of 1 mL. Samples were then rotated end-over-end overnight at 4 °C.

100 µL sheep anti-rat IgG Dynabeads were washed thrice with 1 mL PBS. Platelet lysates were added to the washed beads and rotated end-over-end for 1 h at RT.

Supernatants were collected and the beads were first washed three times with 400 µL PBS. Then they were washed five times with 200 µL 50 mM Tris, pH 7.5. Beads were then resuspended in 100 µL 100 mM Tris, pH 7.5 and frozen at -20 °C until MS analysis. These experiments were performed in triplicates for three different donors.

#### Enzymatic conversion of H antigen to B antigen in type O platelet lysates.

Reduced and alkylated type O platelet lysate was incubated in a reaction mixture with 1.5 mM uridine diphosphate galactose (UDP-galactose), 50 mM 2-[4-(2-hydroxyethyl)piperazin-1-yl]ethanesulfonic acid (HEPES), pH 6.5, 5 mM manganese(II) chloride ($MnCl_2$), and 12.5 µg/mL glycosyltransferase type B (GTB) overnight at 37 °C. A control sample without GTB was prepared.

#### Enrichment of B antigen carrying glycoproteins from GTB-treated type O platelet lysates.

Reduced and alkylated platelet lysates were treated with or without GTB as described above and then buffer exchanged into 50 mM HEPES, pH 6.5 using 5 mL Zeba spin desalting columns, 7K MWCO, following the manufacturer’s protocol.

100 µL rat anti-mouse IgM Dynabeads were washed thrice with 1 mL PBS. Platelet lysates were added to the washed beads and rotated end-over-end for 1 h at 4 °C. Beads were magnetized for 2 min at RT. The supernatant was collected, and the beads were discarded. BCA assay was used to measure the total protein concentrations of the supernatants.

Anti-B antibody was used for B antigen glycoprotein enrichment. Enrichment of each set of samples was completed in triplicate using 1 mg of labelled platelet lysate and 5 mg of anti-B antibody. The platelet lysate-antibody mixture was diluted in PBS-T (0.02% Tween 20) to a final volume of 1 mL. Samples were then rotated end-over-end overnight at 4 °C.

100 µL rat anti-mouse IgM Dynabeads were washed trice with 1 mL PBS. Platelet lysate-antibody mixtures were added to the beads and rotated end-over-end for 1 h at RT. Beads were magnetized and the supernatant was separated. Then beads were washed three times with 400 µL PBS.

After that, the beads were washed five times with 200 µL 50 mM Tris, pH 7.5 and finally resuspended in 100 µL 100 mM Tris, pH 7.5 and frozen at -20 °C until mass spectrometry (MS) analysis. These experiments were performed in triplicate for the three donors used in the anti-H enrichment approach described above.

#### SDS-PAGE (sodium dodecyl sulfate polyacrylamide gel electrophoresis).

4X Laemmli sample buffer with 2-mercaptoethanol was added to protein samples, which were then heated at 95 °C for 5 min. The samples were separated by SDS-PAGE using a 4-12% Criterion XT precast Bis-Tris gel in 1X XT 3-(morpholin-4-yl)propane-1-sulfonic acid (MOPS) buffer.

#### Anti-A, anti-B and anti-H Western blotting.

Protein samples were separated by SDS-PAGE as described above. Proteins were transferred to a 0.45 µm nitrocellulose membrane for immunoblotting using a Trans-Blot Turbo transfer system. Membranes were blocked in Intercept (PBS) blocking buffer for 1 h at RT. Anti-A and anti-B were diluted 1:10 in Intercept (PBS) blocking buffer containing 0.2% Tween 20;[4] anti-H was used in a final concentration of 10 ug/mL in Intercept (PBS) blocking buffer containing 0.1%

Tween 20. These primary antibody solutions were incubated on the membranes for 1 h at RT or overnight at 4 °C. Then the membranes were washed with 0.1% PBS-T for 3 min, 3 times. Secondary antibodies were diluted in Intercept (PBS) blocking buffer containing 0.4% Tween 20 for anti-A and anti-B, and in Intercept (PBS) blocking buffer containing 0.2% Tween 20 for anti-H. Membranes were incubated with the following secondary antibodies in a 1:10,000 dilution for 1 h at RT: IRDye 800 CW goat anti-mouse IgM for A and B antigen detection and IRDye 680RD goat anti-rat IgG for H antigen detection. Following secondary antibody incubation, the membranes were washed with 0.1% PBS-T for 3 min, 3 times, and imaged on a ChemiDoc MP imaging system.

Because type A and B donors have varying amounts of A or B antigen expression respectively, donors showing higher anti-A or anti-B reactivity on Western blot were selected for the immunoprecipitation and Western blot experiments used to confirm candidate glycoproteins as described below.

#### Western blot total protein staining.

Western blots were incubated in Revert 520 or 700 total protein stain for 5 min at RT, rinsed with water three times and imaged on a ChemiDoc MP imaging system.

#### On bead digestion and tandem mass tag (TMT) labeling.

Protein-coated beads were washed three times with PBS. The beads were suspended in 200 mM EPPS pH 8.5 and digested for 6 h with 1 µg trypsin. Acetonitrile was added to each sample to achieve a final concentration of ~33%. Each sample was labelled with ~62.5 µg of TMTpro reagents (ThermoFisher Scientific). Following confirmation of satisfactory labelling (>97%), excess TMT was quenched by addition of hydroxylamine to a final concentration of 0.3%. The full volume from each sample was pooled and acetonitrile was removed by vacuum centrifugation. The samples were acidified with formic acid and desalted by StageTip eluted into autosampler inserts (ThermoFisher Scientific), dried in a SpeedVac and reconstituted with 5% acetonitrile, 5% formic acid for LC-MS/MS analysis.

#### Liquid chromatography and tandem mass spectrometry.

Mass spectrometric data were collected on an Orbitrap Eclipse mass spectrometer coupled to a Proxeon NanoLC-1000 UHPLC (Thermo Fisher Scientific). The 100 µm capillary column was packed in-house with 35 cm of Accucore 150 resin (2.6 µm, 150Å; ThermoFisher Scientific). Data were acquired for 180 min per run. A FAIMS device was enabled during data collection and compensation voltages were set at -40 V, -60 V, and -80 V.[5] MS1 scans were collected in the Orbitrap (resolution – 60,000; scan range – 400-1600 Th; automatic gain control (AGC) – $4x10^5$; maximum ion injection time – automatic). MS2 scans were collected in the Orbitrap following higher-energy collision dissociation (HCD; resolution – 50,000; AGC – $1.25x10^5$; normalized collision energy – 36; isolation window – 0.5 Th; maximum ion injection time – 100 ms.

#### Mass spectrometry data analysis.

Database searching included all entries from the human UniProt Database (Proteome ID UP00000564, downloaded in May 2021).[6] The database was concatenated with one composed of all protein sequences for that database in the reversed order.[7] Raw files were converted to mzXML, and monoisotopic peaks were re-assigned using Monocle.[8] Searches were performed with Comet using a 50-ppm precursor ion tolerance and fragment bin tolerance of 0.02.[9] TMTpro labels on lysine residues and peptide N-termini (+304.207 Da), as well as carbamidomethylation of cysteine residues (+57.021 Da) were set as static modifications, while oxidation of methionine residues (+15.995 Da) was set as a variable modification. Peptide-spectrum matches (PSMs) were adjusted to a 1% false discovery rate (FDR) using a linear discriminant after which proteins were assembled further to a final protein-level FDR of 1% analysis.[10] TMT reporter ion intensities were measured using a 0.003 Da window around the theoretical m/z for each reporter ion. Proteins were quantified by summing reporter ion counts across all matching PSMs. More specifically, reporter ion intensities were adjusted to correct for the isotopic impurities of the different TMTpro reagents according to manufacturer specifications. Peptides were filtered to exclude those with a summed signal-to-noise (SN) < 180 across all TMT channels and < 0.5 precursor isolation specificity. The S/N measurements of peptides assigned to each protein were summed (for a given protein).

Proteins detected across all three donors were identified and averaged. The volcano plots show log2-transformed protein ratios of sample versus control on the x-axis and log10 LFQ protein intensities on the y-axis.

GTB, which was added to the experimental samples but not to the control samples, showed the highest fold change in the anti-B enrichment approach, as expected, and was excluded from downstream analysis.

One of the control samples of the anti-B enrichment approach was identified as an outlier and excluded from further downstream evaluation (Figure S3). The sample showed a higher protein concentration, which could be caused by precipitation of protein on the beads or incomplete washing.

#### Protein Enrichment Analysis.

Enrichment analysis was performed in R (version 4.5.2) using the Bioconductor packages clusterProfiler (version 4.18.4) and ReactomePA (version 1.54.0). Gene symbols were converted to Entrez Gene identifiers using the bitr function from clusterProfiler, referencing the org.Hs.eg.db annotation package (version 3.22.0) for *Homo sapiens*. To account for detection bias inherent to the proteomic dataset, the statistical background for all enrichment tests was restricted to the 5025 proteins identified in the platelet proteome, rather than the entire human genome, and candidate enrichment was tested for the 238 proteins of interest.

Over-representation of Gene Ontology (GO) terms was assessed across all three ontologies - Biological Process, Molecular Function, and Cellular Component - using the enrichGO function.[11] KEGG pathway enrichment was performed using enrichKEGG against the *H. sapiens* (hsa) reference pathway set, accessed on August 2, 2026.[12] Reactome pathway enrichment was performed using enrichPathway from ReactomePA, restricted to *H. sapiens*.[13] For each database, enrichment significance was assessed using a hypergeometric test, and resulting p-values were adjusted for multiple testing using the Benjamini-Hochberg (BH) procedure to control the false discovery rate. GO terms were considered significantly enriched at a BH-adjusted p-value < 0.05 and q-value < 0.2; KEGG and Reactome pathways were considered significantly enriched at a BH-adjusted p-value < 0.05. Enriched terms were mapped back to gene symbols for readability. Plots of enrichment results were generated using the enrichplot package.[14]

#### Treatment of type A platelet lysates with α-N-acetylgalactosaminidase (Azyme).

Type A platelet lysate was treated with an exo-α-N-acetylgalactosaminidase (GalNAcEXO, Azyme) for removal of terminal N-acetylgalactosamine (GalNAc) residues on glycans. The platelet lysate was incubated in a reaction mixture with 4.77 mM Tris, pH 7.4, 0.25 U/µg total platelet protein Azyme and MilliQ ultrapure water to reach a total reaction volume of 175 µL at 37 °C, overnight. A control sample without Azyme was prepared.

#### Treatment of type B platelet lysates with α-galactosidase (Bzyme).

Type B platelet lysate was treated with an α-galactosidase (Bzyme) for removal of terminal galactose (Gal) residues on glycans. To this end, the platelet lysate was incubated in 50 mM sodium phosphate, pH 6.5 with 0.01U/µg total platelet protein Bzyme, and MilliQ ultrapure water in a total volume of 420 µL at 37 °C, overnight. A control sample without Bzyme was prepared.

For the P-Selectin immunoprecipitation experiments, cOmplete protease inhibitor cocktail was added according to the manufacturer’s instructions, to prevent digestion of P-Selectin by protease contaminations in the α-galactosidase solution.

#### PECAM1 (CD31) immunoprecipitation from platelet lysates.

Platelet lysates were treated with exo-α-N-acetylgalactosaminidase, α-galactosidase or fucosidases according to the methods described above. 500 µg platelet lysate was added to 12 µg anti-PECAM1 and diluted in 0.02% PBS-T to a total volume of 500 µL. Samples were then rotated end-over-end overnight at 4 °C. Protein-antibody complexes were pulled down by magnetic protein G Dynabeads (100 µL) either at 4 °C, overnight or RT, 3 h, with end-over-end rotation. Beads were then magnetized and washed three times with 400 µL PBS. After the final wash, the beads were resuspended in 200 µL of PBS and transferred to a clean tube. Protein-antibody complexes were eluted off the beads with 60 µL of 4X Laemmli and 2-mercaptoethanol and heating at 95 °C for 7.5 min.

Immunoprecipitated proteins were then analyzed by SDS-PAGE. Proteins were separated by SDS-PAGE as described above. Proteins were transferred to a 0.45 µm nitrocellulose membrane for immunoblotting using a Trans-Blot Turbo transfer system. Membranes were blocked in Intercept (PBS) blocking buffer for 1 h at RT. Anti-A, anti-B, anti-H immunoblotting was performed as described above. Anti-PECAM1 was diluted 1:10,000 in 0.2% PBS-T and incubated for 1 h at RT. Membranes were washed with 0.1% PBS-T for 3 min, three times. Starbright Blue 700 goat anti-rabbit IgG (1:2,500) in 0.2% Tween 20 was used for detection of PECAM1. The secondary antibody was incubated for 1 h at RT, then the membranes were washed with 0.1% PBS-T for 3 min, three times. Membranes were stained for total protein signal as described above and imaged on a ChemiDoc MP imaging system.

#### GPIIb (CD41) immunoprecipitation from platelet lysates.

Platelet lysate was treated with exo-α-N-acetylgalactosaminidase as stated above. Samples (500 µg total platelet protein) were added to 12.5 µg anti-GPIIb and diluted in 0.02% PBS-T to a total volume of 500 µL. Samples were then rotated end-over-end overnight at 4 °C. Protein-antibody complexes were pulled down by magnetic protein G Dynabeads (100 µL) at 4 °C, overnight with end-over-end rotation. Beads were then magnetized and washed three times with 400 µL PBS. After the final wash, the beads were resuspended in 200 µL of PBS and transferred to a clean tube. Protein-antibody complexes were eluted off the beads with 40 µL of 4X Laemmli with 2-mercaptoethanol and heating at 95 °C for 7.5 min.

Immunoprecipitated proteins were subjected to SDS-PAGE as described above. Proteins were transferred to a 0.45 µm nitrocellulose membrane for immunoblotting using a Trans-Blot Turbo transfer system. The membranes were blocked in Intercept (PBS) blocking buffer for 1 h at RT. Anti-A immunoblotting was performed as described above. Anti-GPIIb was diluted 1:5,000 in 0.2% PBS-T. Following 1 h primary antibody incubation at RT, membranes were washed with 0.1% PBS-T for 3 min, three times. Starbright Blue 700 goat anti-mouse IgG (1:2,500) in 0.2% Tween 20 was used for detection of GPIIb. The secondary antibody was incubated for 1 h at RT, then the membranes were washed with 0.1% PBS-T for 3 min, three times. Membranes were stained for total protein signal as described above and imaged on a ChemiDoc MP imaging system.

#### GPIV (CD36) immunoprecipitation from platelet lysates.

Platelet lysate was treated with exo-α-N-acetylgalactosaminidase as stated above. Samples (500 µg total platelet protein) were added to 8 µg anti-GPIV and diluted in 0.02% PBS-T to a total volume of 500 µL. Samples were then rotated end-over-end overnight at 4 °C. Protein-antibody complexes were pulled down by magnetic protein G Dynabeads (100 µL) at 4 °C, overnight with end-over-end rotation. Beads were then magnetized and washed three times with 400 µL PBS. After the final wash, the beads were resuspended in 200 µL of PBS and transferred to a clean tube. Protein-antibody complexes were eluted off the beads with 35 µL of 4X Laemmli and 2-mercaptoethanol and heating at 95 °C for 7.5 min.

Immunoprecipitated proteins were subjected to SDS-PAGE as described above. Proteins were transferred to a 0.45 µm nitrocellulose membrane for immunoblotting using a Trans-Blot Turbo transfer system. The membrane was blocked in Intercept (PBS) blocking buffer for 1 h at RT. Anti-A immunoblotting was performed as described above. Anti-GPIV was diluted 1:2,000 in 0.2% PBS-T. Following 1 h primary antibody incubation at RT, membranes were washed with 0.1% PBS-T for 3 min, three times. Starbright Blue 700 goat anti-rabbit IgG (1:2,500) in 0.2% Tween 20 was used for detection of GPIV. The secondary antibody was incubated for 1 h at RT, then the membranes were washed with 0.1% PBS-T for 3 min, three times. Membranes were stained for total protein signal as described above and imaged on a ChemiDoc MP imaging system.

#### GPV (CD42d) immunoprecipitation from platelet lysates.

Platelet lysate was treated with exo-α-N-acetylgalactosaminidase as stated above. Samples (500 µg total platelet protein) were added to 5 µg anti-GPV and diluted in 0.02% PBS-T to a total volume of 500 µL. Samples were then rotated end-over-end overnight at 4 °C. Protein-antibody complexes were pulled down by magnetic protein G Dynabeads (100 µL) at 4 °C, overnight with end-over-end rotation. Beads were then magnetized and washed three times with 400 µL PBS. After the final wash, the beads were resuspended in 200 µL of PBS and transferred to a clean tube. Protein-antibody complexes were eluted off the beads with 55 µL of 4X Laemmli and 2-mercaptoethanol and heating at 95 °C for 7.5 min.

Immunoprecipitated proteins were subjected to SDS-PAGE as described above. Proteins were transferred to a 0.45 µm nitrocellulose membrane for immunoblotting using a Trans-Blot Turbo transfer system. The membrane was blocked in Intercept (PBS) blocking buffer for 1 h at RT. Anti-A immunoblotting was performed as described above. Anti-GPV was diluted 1:500 in 0.2% PBS-T. Following 1 h primary antibody incubation at RT, membranes were washed with 0.1% PBS-T for 3 min, three times. Starbright Blue 700 goat anti-rabbit IgG (1:2,500) in 0.2% Tween 20 was used for detection of GPV. The secondary antibody was incubated for 1 h at RT, then the membranes were washed with 0.1% PBS-T for 3 min, three times. Membranes were stained for total protein signal as described above and imaged on a ChemiDoc MP imaging system.

#### P-Selectin (CD62P) immunoprecipitation from platelet lysates.

Platelet lysates were treated with exo-α-N-acetylgalactosaminidase, α-galactosidase or fucosidases according to the methods described above. 500 µg platelet lysate was added to 2.4 µg anti-CD62P and diluted in 0.02% PBS-T to a total volume of 500 µL. Samples were then rotated end-over-end overnight at 4 °C. Protein-antibody complexes were pulled down by magnetic protein A Dynabeads (100 µL) at 4 °C, overnight with end-over-end rotation. Beads were then magnetized and washed three times with 400 µL PBS. After the final wash, the beads were resuspended in 200 µL of PBS and transferred to a clean tube. Protein-antibody complexes were eluted off the beads with 40 µL of 4X Laemmli and 2-mercaptoethanol and heating at 95 °C for 7.5 min.

Samples were then subjected to SDS-PAGE as described above. Proteins were transferred to a 0.45 µm nitrocellulose membrane for immunoblotting using a Trans-Blot Turbo transfer system. Membranes were blocked in Intercept (PBS) blocking buffer for 1 h at RT. Anti-A, anti-B, anti-H immunoblotting was performed as described above. Anti-P-Selectin was diluted 1:10,000 in 0.2% PBS-T. After primary antibody incubation, membranes were washed with 0.1% PBS-T for 3 min, three times. VRDye 549 goat anti-rabbit IgG (1:14,000) in 0.2% Tween 20 was used for detection of P-Selectin. The secondary antibody was incubated for 1 h at RT, then the membranes were washed with 0.1% PBS-T for 3 min, three times. Membranes were stained for total protein signal as described above and imaged on a ChemiDoc MP imaging system.

#### DEP-1 (CD148) immunoprecipitation from platelet lysates.

Platelet lysates were treated with exo-α-N-acetylgalactosaminidase, α-galactosidase, GTB or fucosidases according to the methods described above. 975 µg platelet lysate was added to 3.2 µg anti-DEP-1 and diluted in 0.02% PBS-T to a total volume of 500 µL. Samples were then rotated end-over-end overnight at 4 °C. Protein-antibody complexes were pulled down by magnetic protein G Dynabeads (100 µL) at 4 °C, overnight with end-over-end rotation. Beads were then magnetized and washed three times with 400 µL PBS. After the final wash, the beads were resuspended in 200 µL of PBS and transferred to a clean tube. Protein-antibody complexes were eluted off the beads with 40 µL of 4X Laemmli and 2-mercaptoethanol and heating at 95 °C for 7.5 min.

Samples were then subjected to SDS-PAGE as described above. Proteins were transferred to a 0.45 µm nitrocellulose membrane for immunoblotting using a Trans-Blot Turbo transfer system. Membranes were blocked in Intercept (PBS) blocking buffer for 1 h at RT. Anti-A, anti-B, anti-H immunoblotting was performed as described above. Anti-DEP-1 was diluted 1:10,000 in 0.2% PBS-T. After primary antibody incubation, membranes were washed with 0.1% PBS-T for 3 min, three times. StarBright 700 goat anti-mouse IgG (1:2,500) in 0.2% Tween 20 was used for detection of DEP-1. The secondary antibody was incubated for 1 h at RT, then the membranes were washed with 0.1% PBS-T for 3 min, three times. Membranes were stained for total protein signal as described above and imaged on a ChemiDoc MP imaging system.

#### ITGA5 (CD49e) immunoprecipitation from platelet lysates.

Platelet lysates were treated with exo-α-N-acetylgalactosaminidase or α-galactosidase according to the methods described above. Platelet lysate samples (950 µg total protein) were added to 2.4 µg anti-Integrin alpha 5 (Abcam) and diluted in 0.02% PBS-T to a total volume of 500 µL. The samples were then rotated end-over-end overnight at 4 °C. Protein-antibody complexes were pulled down by magnetic protein G Dynabeads (100 µL) at 4 °C overnight or at RT for 3 h with end-over-end rotation. Beads were then magnetized and washed three times with 400 µL PBS. After the final wash, the beads were resuspended in 200 µL of PBS and transferred to a clean tube. Protein-antibody complexes were eluted off the beads with 40 µL of 4X Laemmli and 2-mercaptoethanol and heating at 95 °C for 7.5 min.

Samples were then subjected to SDS-PAGE as described above. Proteins were transferred to a 0.45 µm nitrocellulose membrane for immunoblotting using a Trans-Blot Turbo transfer system. Membranes were blocked in Intercept (PBS) blocking buffer for 1 h at RT. Anti-A and anti-B immunoblotting was performed as described above. Anti-ITGA5 was diluted 1:2,000 in 0.2% PBS-T. After primary antibody incubation overnight at 4 °C, membranes were washed with 0.1% PBS-T for 3 min, three times. Starbright Blue 700 goat anti-rabbit IgG (1:2,500) in 0.2% Tween 20 was used to detect ITGA5. The secondary antibody was incubated for 1 h at RT, the membranes were washed three times with 0.1% PBS-T for 3 min, stained for total protein signal as described above and imaged on a ChemiDoc MP imaging system.

#### ITGA6 (CD49f) immunoprecipitation from platelet lysates.

Platelet lysates were treated with fucosidases according to the methods described above. Samples (950 µg) were added to Anti-ITGA6 at 1:10 (20 µg/mL) and diluted in 0.02% PBS-T to a total volume of 500 µL. Samples were then rotated end-over-end overnight at 4 °C. Protein-antibody complexes were pulled down by magnetic protein G Dynabeads (100 µL) at 4 °C, overnight with end-over-end rotation. Beads were then magnetized and washed three times with 400 µL PBS. After the final wash, the beads were resuspended in 200 µL of PBS and transferred to a clean tube. Protein-antibody complexes were eluted off the beads with 35 µL of 4X Laemmli with 2-mercaptoethanol and heating at 95 °C for 7.5 min.

Immunoprecipitated proteins were then analyzed by SDS-PAGE. Proteins were separated by SDS-PAGE using a 4-12% Criterion XT precast Bis-Tris gel in 1X XT MOPS buffer. Proteins were transferred to a 0.45 µm nitrocellulose membrane for immunoblotting using a Trans-Blot Turbo transfer system. Membranes were blocked in Intercept (PBS) blocking buffer for 1-2 h at RT. Blots were incubated with primary antibodies diluted in Intercept (PBS) blocking buffer containing 0.2% Tween 20 overnight at 4 °C. The following primary antibodies were used: anti-A or anti-B (1:10) and Anti-Integrin alpha 6 (1:2,000). Following primary antibody incubation, membranes were washed with 0.1% PBS-T for 3 min, three times. Secondary antibodies were diluted in Intercept (PBS) blocking buffer containing 0.4% or 0.2% Tween 20, respectively. Membranes were incubated with the following secondary antibodies for 1 h at RT: IRDye 800 CW goat anti-rat IgG (1:10,000) for A or B antigen detection and Starbright Blue 700 goat anti-rabbit IgG (1:2,500). Following secondary antibody incubation, membranes were washed with 0.1% PBS-T for 3 min, three times. Membranes were stained for total protein signal as described above and imaged on a ChemiDoc MP imaging system.

### Supplemental Figures

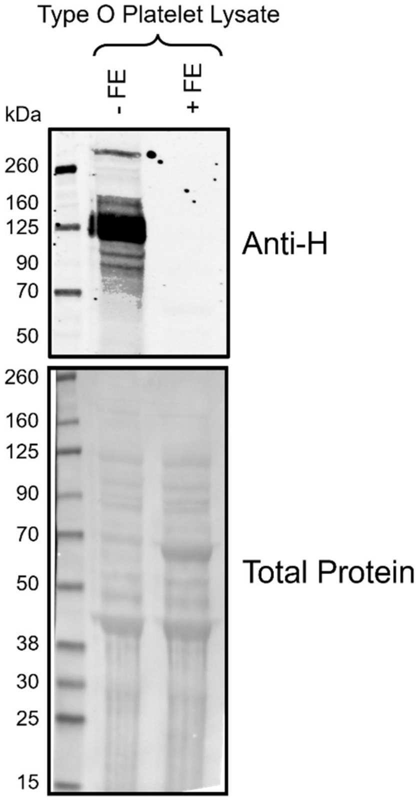

**Figure S1.** Incubation of type O platelet lysate with fucosidases (FE) leads to impeded reactivity with anti-H due to removal of the fucose from the H-antigens.

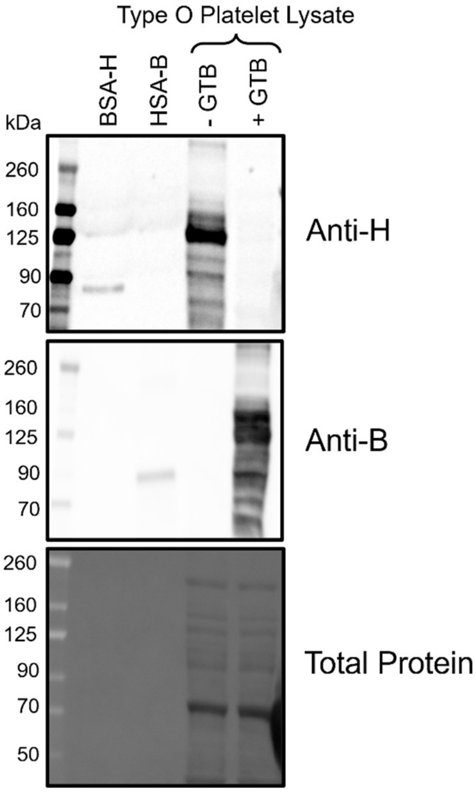

**Figure S2.** Incubation of type O platelet lysate with ABO glycosyltransferase type B (GTB) and UDP-galactose leads to conversion of H-antigens on glycoproteins to B-antigens. HSA-B: human serum albumin chemically modified with a B-antigen, BSA-H: bovine serum albumin chemically modified with a H-antigen.

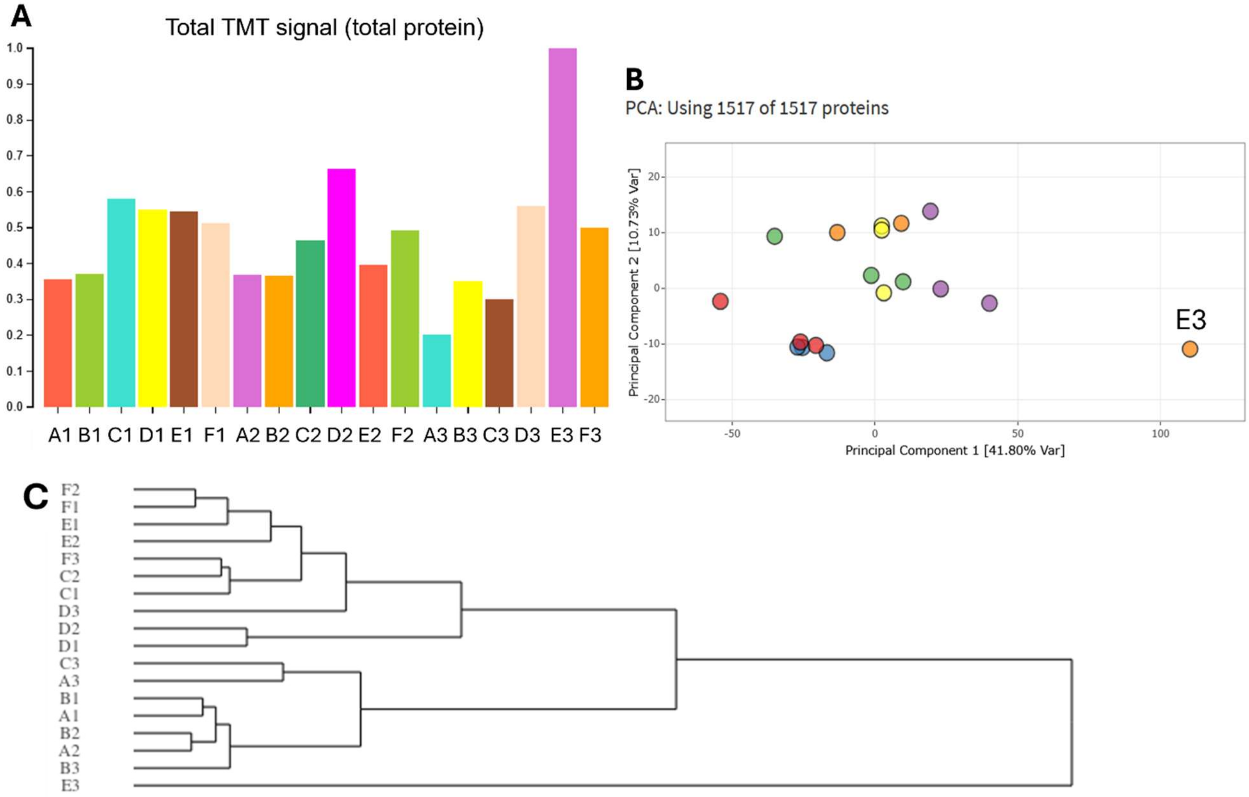

**Figure S3.** One replicate control sample from the anti-B approach (third control replicate of third donor, sample “E3”) was identified as outlier and excluded from downstream evaluation. (A) Total tandem mass tag (TMT) signal showing that the respective sample contained significantly more protein than the other samples. Principal component analysis (B) and dendrogram (C) showing that the sample differs from its replicates and all other samples.

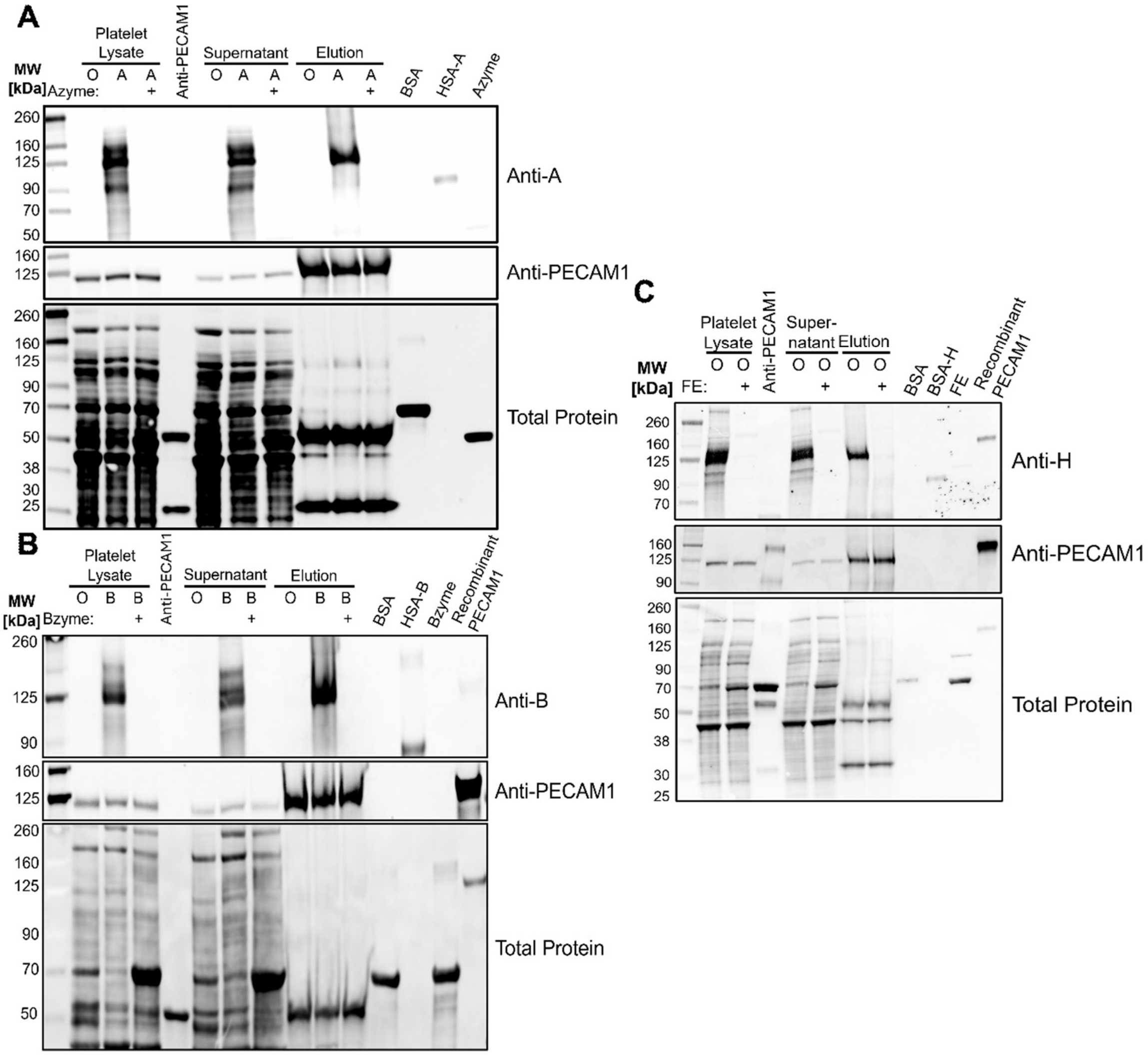

**Figure S4.** PECAM1 (CD31) from human platelets carries ABO(H) antigens. PECAM1 was immunoprecipitated from type A platelets with and without α-N-acetylgalactosaminidase (Azyme), type B platelets with and without α-galactosidase (Bzyme) and type O platelets with and without fucosidase (FE) treatment respectively. Immunoprecipitation inputs, supernatants and elutions were analyzed by Western blot with an anti-PECAM1 antibody and anti-A (A), anti-B (B) or anti-H (C). Blots were also incubated in total protein stain. Under reducing conditions, PECAM1 migrates with an apparent molecular weight of around 125 kDa. In the elution lanes, the band in the anti-PECAM1 blots overlaps with the one in the respective anti-A, anti-B or anti-H blot. This figure shows replicates of the blots in Figure 6, using different donors.

MW: molecular weight, BSA: bovine serum albumin, HSA-A: human serum albumin chemically modified with an A-antigen, HSA-B: human serum albumin chemically modified with a B-antigen, BSA-H: bovine serum albumin chemically modified with a H-antigen.

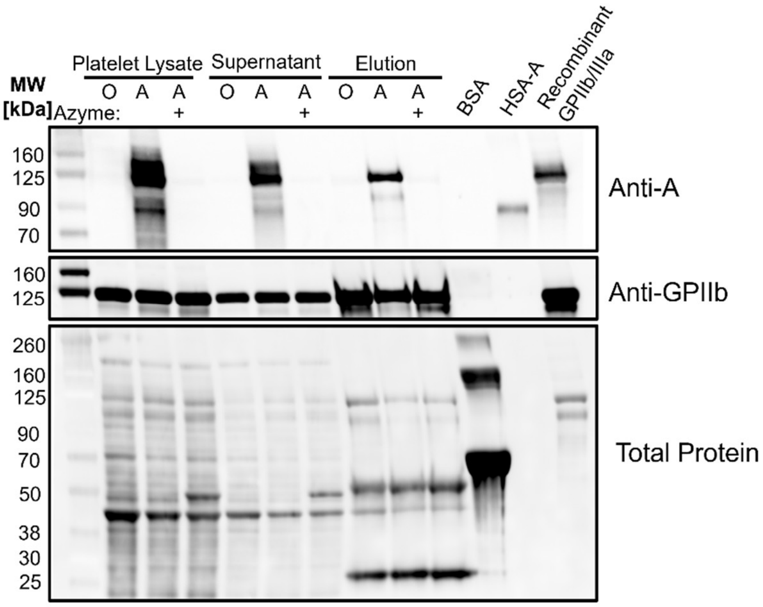

**Figure S5.** GPIIb (CD41) from type A platelets carries A-antigen. GPIIb was immunoprecipitated from type O platelet lysate, type A platelet lysate and type A platelet lysate treated with α-N-acetylgalactosaminidase (Azyme). Immunoprecipitation inputs, supernatants and elutions were analyzed by Western blot with an anti-GPIIb antibody and anti-A. Blots were also incubated in total protein stain. Under reducing conditions, GPIIb migrates with an apparent molecular weight of around 120 kDa. In the elution lanes, the band in the anti-A blot overlaps with the respective one in the anti-GPIV blot.
MW: molecular weight, BSA: bovine serum albumin, HSA-A: human serum albumin chemically modified with an A-antigen.

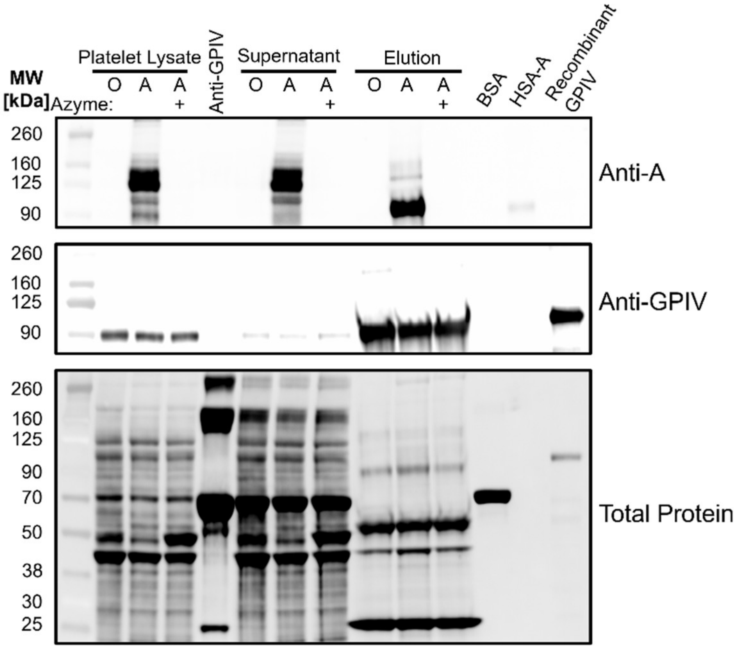

**Figure S6.** GPIV (CD36) from type A platelets carries A-antigen. GPIV was immunoprecipitated from type O platelet lysate, type A platelet lysate and type A platelet lysate treated with α-N-acetylgalactosaminidase (Azyme). Immunoprecipitation inputs, supernatants and elutions were analyzed by Western blot with an anti-GPIV antibody and anti-A. Blots were also incubated in total protein stain. Under reducing conditions, GPIV migrates with an apparent molecular weight of around 90 kDa. In the elution lanes, the band in the anti-A blot overlaps with the respective one in the anti-GPIV blot.

MW: molecular weight, BSA: bovine serum albumin, HSA-A: human serum albumin chemically modified with an A-antigen.

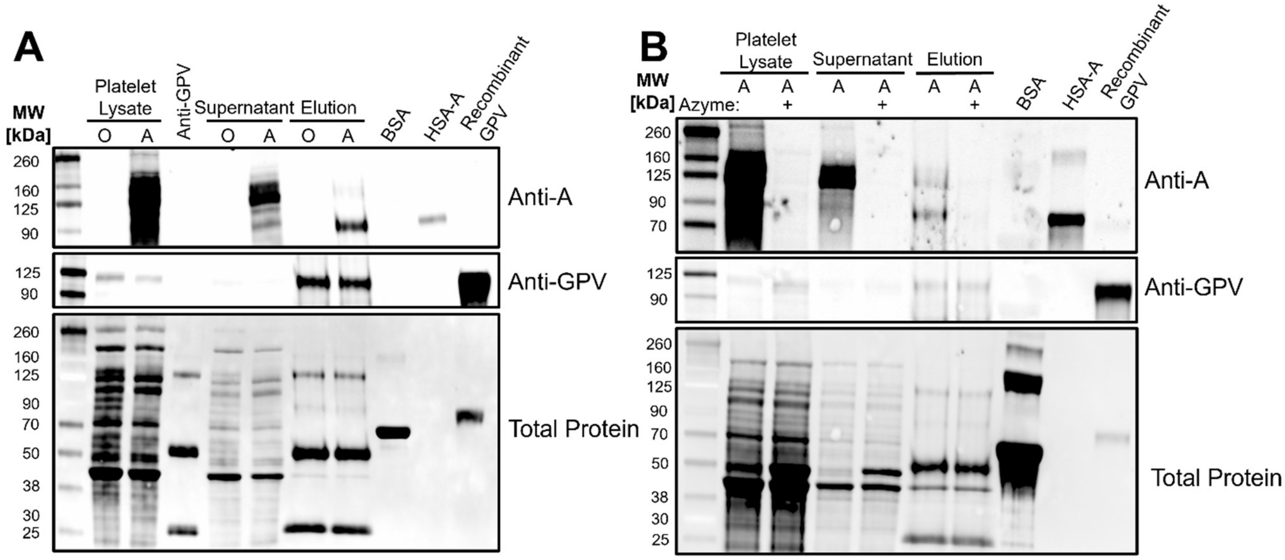

**Figure S7.** GPV (CD42d) from type A platelets carries A-antigen. (A) GPV was immunoprecipitated from type O platelet lysate and type A platelet lysate. (B) GPV was immunoprecipitated from type A platelet lysate and type A platelet lysate treated with α-N-acetylgalactosaminidase (Azyme).

Immunoprecipitation inputs, supernatants and elutions were analyzed by Western blot with an anti-GPV antibody and anti-A. Blots were also incubated in total protein stain. Under reducing conditions, GPV migrates with an apparent molecular weight of around 90 kDa. In the elution lanes, the band in the anti-A blot overlaps with the respective one in the anti-GPV blot.

MW: molecular weight, BSA: bovine serum albumin, HSA-A: human serum albumin chemically modified with an A-antigen.

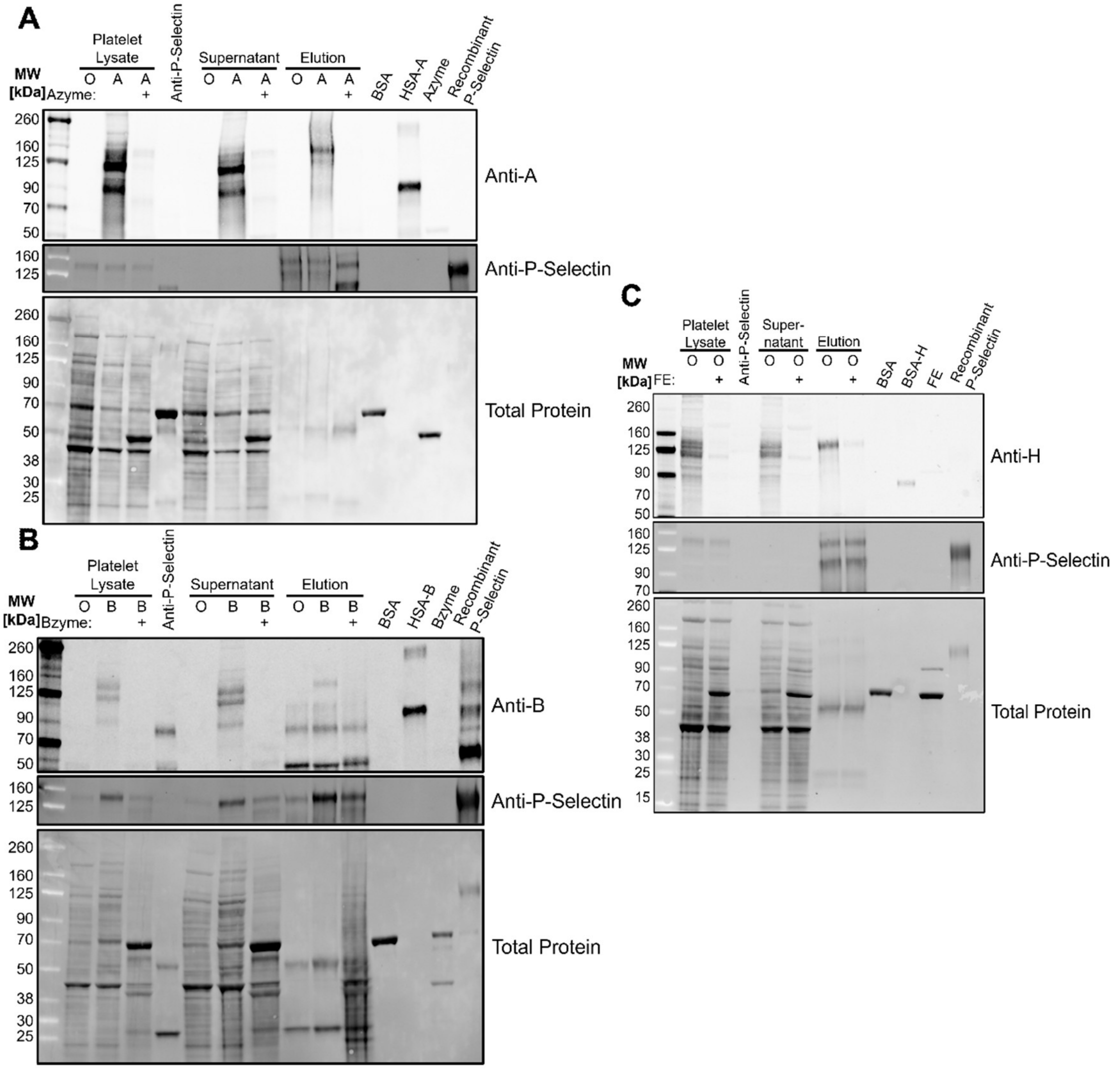

**Figure S8.** P-Selectin (CD62P) from human platelets carries ABO(H) antigens. P-Selectin was immunoprecipitated from type A platelets with and without α-N-acetylgalactosaminidase (Azyme), type B platelets with and without α-galactosidase (Bzyme) and type O platelets with and without fucosidase (FE) treatment respectively. Immunoprecipitation inputs, supernatants and elutions were analyzed by Western blot with an anti-P-Selectin antibody and anti-A (A), anti-B (B) or anti-H (C). Blots were also incubated in total protein stain. Under reducing conditions, P-Selectin migrates with an apparent molecular weight of around 140 kDa. In the elution lanes, the band in the anti-P-Selectin blots overlaps with the one in the respective anti-A, anti-B or anti-H blot. This figure shows replicates of the blots in Figure 7, using different donors.

MW: molecular weight, BSA: bovine serum albumin, HSA-A: human serum albumin chemically modified with an A-antigen, HSA-B: human serum albumin chemically modified with a B-antigen, BSA-H: bovine serum albumin chemically modified with a H-antigen.

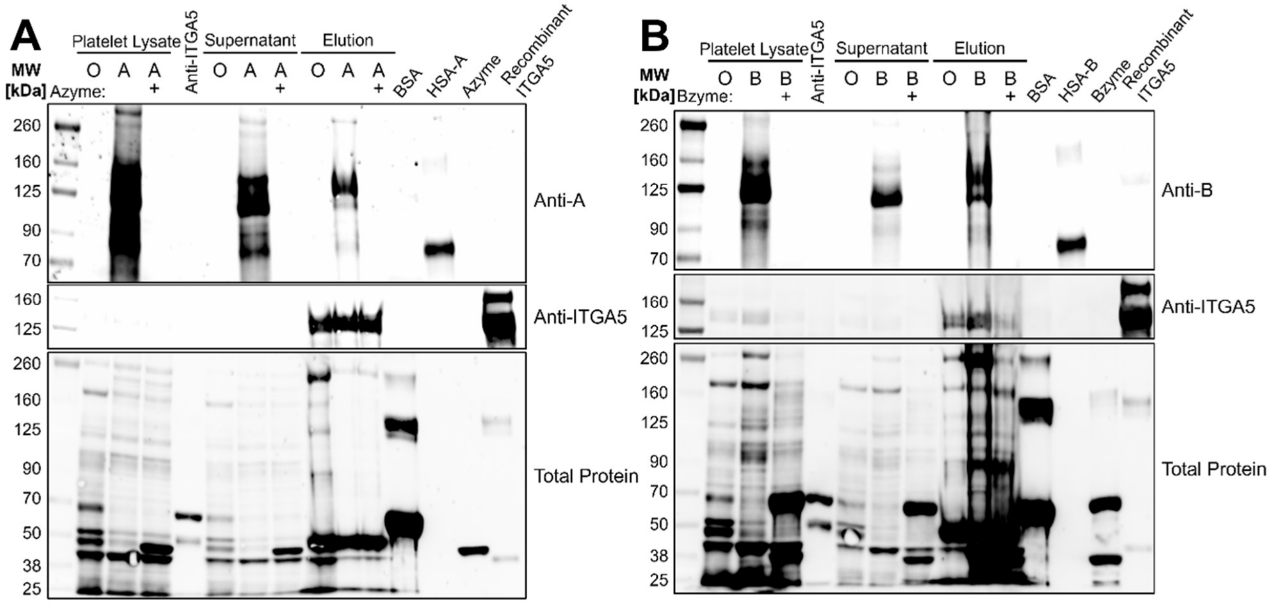

**Figure S9.** ITGA5 (CD49e) carries A and B antigens. ITGA5 was immunoprecipitated from type A platelet lysates treated with and without α-N-acetylgalactosaminidase (Azyme) and type B platelets with and without α-galactosidase (Bzyme). Immunoprecipitation inputs, supernatants and elutions were analyzed by Western blot with an anti-ITGA5 antibody and anti-A (A) or anti-B (B). Blots were also incubated in total protein stain. ITGA5 migrates with an apparent molecular weight of approximately 140 kDa. In the elution lanes, the band in the anti-ITGA5 blots overlaps with the one in the respective anti-A or anti-B blot.
MW: molecular weight, BSA: bovine serum albumin, HSA-A: human serum albumin chemically modified with an A-antigen, HSA-B: human serum albumin chemically modified with a B-antigen.

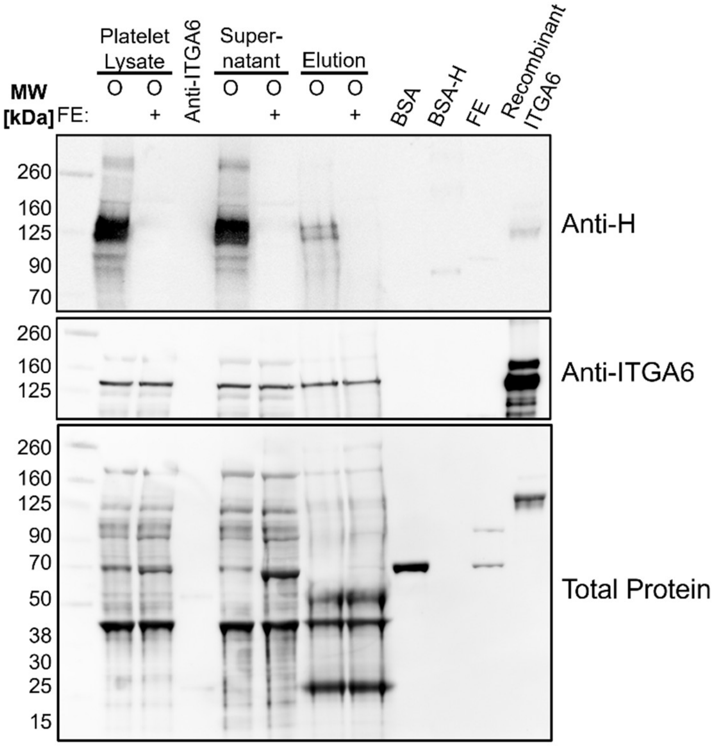

**Figure S10.** ITGA6 (CD49f) H antigen. ITGA6 was immunoprecipitated from type O platelet lysates treated with and without fucosidases (FE). Immunoprecipitation inputs, supernatants and elutions were analyzed by Western blot with an anti-ITGA6 antibody and anti-H. Blots were also incubated in total protein stain. ITGA6 migrates with an apparent molecular weight of approximately 130 kDa. In the elution lanes, the band in the anti-ITGA6 blots overlaps with the one in the respective anti-H blot.
MW: molecular weight, BSA: bovine serum albumin, BSA-H: bovine serum albumin chemically modified with a H-antigen.

### Supplemental Tables

**Table S1.** Gene symbols, names and CD designations of platelet proteins carrying ABO(H) antigens.

| Gene symbol | Protein name | Alternative names | CD designation |
| --- | --- | --- | --- |
| PECAM1 | Platelet endothelial cell adhesion molecule | PECAM-1 | CD31 |
| CD36 | Platelet glycoprotein 4 | GPIV, GPIIIb | CD36 |
| GP1BA | Platelet glycoprotein Ib alpha chain | GPIbα | CD42b |
| GP5 | Platelet glycoprotein V | GPV | CD42d |
| ITGA2B | Integrin alpha-IIb | GPIIb | CD41 |
| ITGB3 | Integrin beta-3 | GPIIIa | CD61 |
| SELP | P-selectin | GMP-140, PADGEM | CD62P |
| PTPRJ | Receptor-type tyrosine-protein phosphatase eta | DEP1 | CD148 |
| ITGA5 | Integrin alpha-5 | Fibronectin receptor alpha subunit, VLA-5α | CD49e |
| ITGA6 | Integrin alpha-6 | VLA-6α | CD49f |
| CD109 | CD109 antigen | - | CD109 |
| VWF | von Willebrand factor | - | - |
| A2M | Alpha-2-macroglobulin | α2M | - |

### Supplemental References

(1) Bandrowski, A.; Pairish, M.; Eckmann, P.; Grethe, J.; Martone, M. E. The Antibody Registry: Ten Years of Registering Antibodies. *Nucleic Acids Res* **2023**, *51* (D1), D358–D367. https://doi.org/10.1093/nar/gkac927

(2) Tiwari, A.; Gautam, D.; Kulkarni, P. P.; Ekhlak, M.; Sonkar, V. K.; Agrawal, V.; Dash, D. Noncanonical Sonic Hedgehog Signaling Amplifies Platelet Reactivity and Thrombogenicity. *Blood Adv* **2022**, *6* (17), 5024–5040. https://doi.org/10.1182/bloodadvances.2021006560

(3) Tulin, E. K. C.; Muerner, L.; McKitrick, T. R.; Tilton, C. A.; Pepi, L. E.; Jia, T.; Noel, M.; Zheng, L. Y.; Stowell, S. R.; von Gunten, S.; Heimburg-Molinaro, J.; Cummings, R. D. Blood Group O Expression in Normal Tissues and Tumors. *The FEBS Journal* *n/a* (n/a). https://doi.org/10.1111/febs.70172

(4) Tiemeyer, K. H.; Appah-Sampong, A. A.; Hollenhorst, M. A. Western Blot Detection of Blood Group A and B Antigens. In *Methods in Transfusion Medicine*; Stowell, S. R., Arthur, C. M., Eds.; Springer US: New York, NY, 2026; pp 751–760. https://doi.org/10.1007/978-1-0716-5376-0_44

(5) Schweppe, D. K.; Prasad, S.; Belford, M. W.; Navarrete-Perea, J.; Bailey, D. J.; Huguet, R.; Jedrychowski, M. P.; Rad, R.; McAlister, G.; Abbatiello, S. E.; Woulters, E. R.; Zabrouskov, V.; Dunyach, J.-J.; Paulo, J. A.; Gygi, S. P. Characterization and Optimization of Multiplexed Quantitative Analyses Using High-Field Asymmetric-Waveform Ion Mobility

Mass Spectrometry. *Anal Chem* **2019**, *91* (6), 4010–4016. https://doi.org/10.1021/acs.analchem.8b05399

(6) The UniProt Consortium. UniProt: The Universal Protein Knowledgebase in 2025. *Nucleic Acids Res* **2025**, *53* (D1), D609–D617. https://doi.org/10.1093/nar/gkae1010

(7) Elias, J. E.; Gygi, S. P. Target-Decoy Search Strategy for Increased Confidence in Large-Scale Protein Identifications by Mass Spectrometry. *Nat Methods* **2007**, *4* (3), 207–214. https://doi.org/10.1038/nmeth1019

(8) Rad, R.; Li, J.; Mintseris, J.; O’Connell, J.; Gygi, S. P.; Schweppe, D. K. Improved Monoisotopic Mass Estimation for Deeper Proteome Coverage. *J Proteome Res* **2021**, *20* (1), 591–598. https://doi.org/10.1021/acs.jproteome.0c00563

(9) Eng, J. K.; Jahan, T. A.; Hoopmann, M. R. Comet: An Open-Source MS/MS Sequence Database Search Tool. *Proteomics* **2013**, *13* (1), 22–24. https://doi.org/10.1002/pmic.201200439

(10) Huttlin, E. L.; Jedrychowski, M. P.; Elias, J. E.; Goswami, T.; Rad, R.; Beausoleil, S. A.; Villén, J.; Haas, W.; Sowa, M. E.; Gygi, S. P. A Tissue-Specific Atlas of Mouse Protein Phosphorylation and Expression. *Cell* **2010**, *143* (7), 1174–1189. https://doi.org/10.1016/j.cell.2010.12.001

(11) Ashburner, M.; Ball, C. A.; Blake, J. A.; Botstein, D.; Butler, H.; Cherry, J. M.; Davis, A. P.; Dolinski, K.; Dwight, S. S.; Eppig, J. T.; Harris, M. A.; Hill, D. P.; Issel-Tarver, L.; Kasarskis, A.; Lewis, S.; Matese, J. C.; Richardson, J. E.; Ringwald, M.; Rubin, G. M.; Sherlock, G. Gene Ontology: Tool for the Unification of Biology. The Gene Ontology Consortium. *Nat Genet* **2000**, *25* (1), 25–29. https://doi.org/10.1038/75556

(12) Kanehisa, M.; Goto, S. KEGG: Kyoto Encyclopedia of Genes and Genomes. *Nucleic Acids Res* **2000**, *28* (1), 27–30. https://doi.org/10.1093/nar/28.1.27

(13) Milacic, M.; Beavers, D.; Conley, P.; Gong, C.; Gillespie, M.; Griss, J.; Haw, R.; Jassal, B.; Matthews, L.; May, B.; Petryszak, R.; Ragueneau, E.; Rothfels, K.; Sevilla, C.; Shamovsky, V.; Stephan, R.; Tiwari, K.; Varusai, T.; Weiser, J.; Wright, A.; Wu, G.; Stein, L.; Hermjakob, H.; D’Eustachio, P. The Reactome Pathway Knowledgebase 2024. *Nucleic Acids Res* **2024**, *52* (D1), D672–D678. https://doi.org/10.1093/nar/gkad1025

(14) Guangchuang Yu. Enrichplot: Visualization of Functional Enrichment Result, 2026. doi:10.18129/B9.bioc.enrichplot
